# RodeOFlow: Integrated behavioural tracking of face and body in head-fixed rodents using optical flow

**DOI:** 10.64898/2026.12.04.770214

**Authors:** Lam Q. Bui, Jakob Faust, Anantu Sunil, Sonja Blumenstock, Ricardo Paricio-Montesinos, Stefan Remy, Janelle M. P. Pakan, Simon Musall, Emilie Macé, Jan Gründemann, Irina Dudanova, Tobias Ackels, Oliver Barnstedt

**Affiliations:** European Neuroscience Institute (ENI-G), A Joint Initiative of University Medical Center Göttingen and Max Planck Institute for Multidisciplinary Sciences, 37077 Göttingen, Germany; Sensory and Motor Neuroscience Programme, Göttingen Graduate Center for Neurosciences, Biophysics, and Molecular Biosciences, 37077 Göttingen, Germany; Multiscale Bioimaging (MBExC) - Cluster of Excellence, Georg-August-University Göttingen, Universitätsmedizin Göttingen, 37075 Göttingen, Germany; Applied Computer Science Programme, Institute of Computer Science, Georg-August University Göttingen, 37077 Göttingen, Germany; University of Bonn, Faculty of Medicine, Sensory Dynamics and Behaviour Laboratory, Institute of Experimental Epileptology and Cognition Research, Venusberg-Campus 1, 53127 Bonn, Germany; Department of Neurobiology, Center for Neural Circuits and behaviour, University of California San Diego, La Jolla, CA, USA; German Center for Neurodegenerative Diseases (DZNE), 53127 Bonn, Germany; Leibniz Institute for Neurobiology, 39118 Magdeburg, Germany; German Center for Mental Health (DZPG), 39120 Magdeburg, Germany; Center for behavioural Brain Sciences, Otto von Guericke University, 39106 Magdeburg, Germany; Otto von Guericke University, 39106 Magdeburg, Germany; Institute of Biological Information Processing IBI-3, Forschungszentrum Jülich, 52428 Jülich, Germany; Institute of Biology 2, RWTH Aachen University, 52074 Aachen, Germany; Dynamics of Excitable Cell Networks Group, Department of Ophthalmology, University Medical Center Göttingen, 37075 Göttingen, Germany; Else Kröner Fresenius Center for Optogenetic Therapies, 37075 Göttingen, Germany; University of Bonn, Medical Faculty, 53127 Bonn, Germany; Max Planck Institute for Biological Intelligence, 82152 Martinsried, Germany; Center for Anatomy, Faculty of Medicine and University Hospital Cologne, University of Cologne, 50931 Cologne, Germany; Cologne Excellence Cluster on Cellular Stress Responses in Aging-Associated Diseases (CECAD), University of Cologne, 50931 Cologne, Germany; Institute of Anatomy and Cell Biology, University of Würzburg, 97070 Würzburg, Germany; Campus Institute for Dynamics of Biological Networks (CIDBN), Georg August University Göttingen, 37073 Göttingen, Germany

**Keywords:** behavioral quantification, dense optical flow, orofacial behavior, locomotion, gait kinematics, behavioral coordination, head-fixed, computer vision

## Abstract

Orofacial movements and locomotion are closely linked to neural population activity, making their precise measurement essential for interpreting neural signals. Yet integrated tools for resolving their rapid dynamics and coordination across behavioural states remain limited. We present RodeOFlow, an open-source Python toolbox combining pretrained deep learning models with region-specific dense optical flow for automated, high-resolution behavioural quantification in head-fixed rodents. RodeOFlow measures pupil size, eye movements and blinks, quantifies whisking, estimates respiration from associated facial movements, and extracts gait parameters across locomotor speeds. We demonstrate its utility by detecting locomotor deficits in a mouse model of Huntington’s disease and by relating whisking phase to thalamic activity in independent datasets. Simultaneous measurements reveal locomotor state-dependent coupling between whisking, respiration and stride. By integrating sparse keypoints with distributed motion signals, RodeOFlow provides a scalable, reproducible framework for quantifying coordinated behaviour across face and body and for interpreting neural population activity.

## Introduction

A central role of the brain is to generate and adapt behaviour. Large-scale recording technologies now allow neuroscientists to measure neural dynamics at an unprecedented spatial and temporal resolution (1, 2). Interpreting these signals, however, requires equally quantitative descriptions of behaviour. This remains particularly challenging for fine-grained behaviours such as sniffing and whisking, which are tightly linked to sensory processing and neural state (3–5), but are mostly quantified using dedicated sensors or specialized experimental setups. At the same time, infrared videos are routinely acquired in many neuroscience experiments, creating a large resource of behavioural information that remains largely unexploited.

Recent applications of machine learning analysis to such video data have substantially improved behavioural quantification. Pose estimation frameworks such as DeepLabCut (DLC) (7), Lightning Pose (LP) (8) or SLEAP (9) provide flexible keypoint tracking, but require task-specific training and are less suited to more distributed movements such as whiskerpad motion. Other approaches, including Facemap (10), summarize facial motion using singular value decomposition (SVD), but the resulting components do not directly identify biologically interpretable behaviours such as sniffing or whisking. More specialized approaches enable supervised behavioural classification (11), detailed three-dimensional facial tracking (12), quantitative gait analysis (13) or extraction of rhythmic facial movements (Face-rhythm) (14), but may require additional training, cameras, hardware or impose experimental constraints. Thus, a need remains for an approach that can automatically extract biologically interpretable behavioural variables from widely used video recording configurations with minimal additional instrumentation.

Here we present RodeOFlow (https://github.com/BarnstedtLab/RodeOFlow), a video analysis toolbox for quantifying fine-scale facial and whole-body behaviour in head-fixed mice from standard infrared camera recordings. RodeOFlow combines keypoint tracking and dense optical flow to quantify pupil dynamics, respiration-related nose motion, whiskerpad movements, and locomotor gait. We validate these measurements against physiological ground truth and established tracking approaches, and show that they recover behaviourally meaningful frequency, phase, and directional information. Finally, we demonstrate how RodeOFlow-derived behavioural variables can be integrated with large-scale electrophysiological recordings to reveal behaviour-related structure in neural population activity as well as distinct contributions of respiratory and stride timing to whisking dynamics across locomotor states.

## Results

### RodeOFlow deploys a highly generalizable keypoint tracking model to extract facial features

We developed an open-source toolbox called RodeOFlow that combines highly generalizable keypoint tracking deep learning models with computer vision algorithms to derive precise high-resolution kinematics (Fig. 1a; Supplementary Video 1).

**Figure 1.**
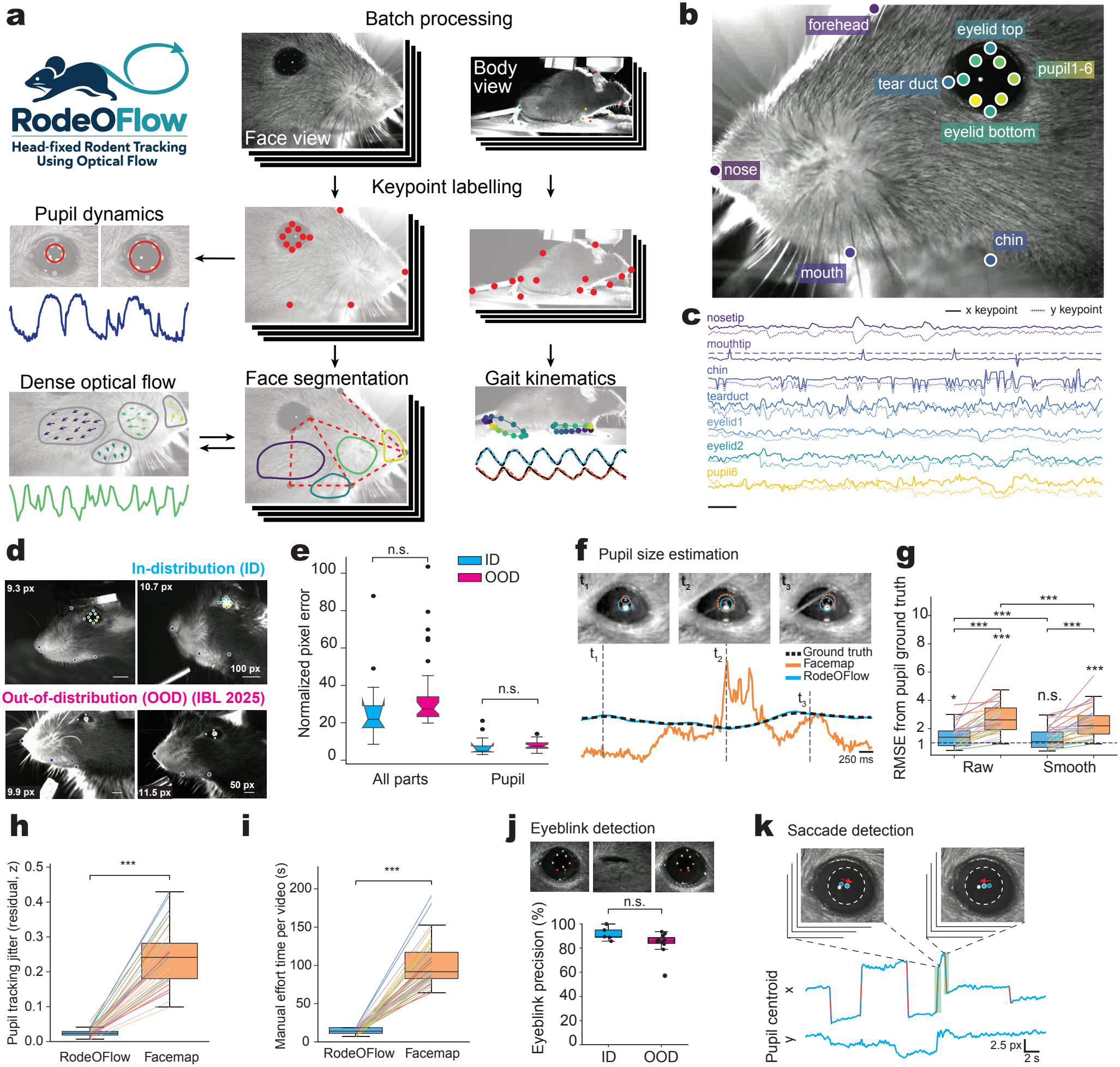
RodeOFlow applies a generalizable pretrained deep learning model to generate facial keypoints for automated pupil and eye measurements in headfixed mice. **a**, RodeOFlow workflow. Facial and body videos are processed with pretrained pose estimation models. Facial keypoints support pupil measurements and regional optical flow analysis; body keypoints support gait analysis. **b**, Thirteen facial keypoints, including six pupil points and two eyelid points. **c**, Example keypoint trajectories; solid and dashed lines indicate horizontal and vertical coordinates. Scale bar, 0.2 *s*. **d**, Example predictions in held-out in-distribution (ID) and out-of-distribution (OOD) videos from International Brain Laboratory (IBL) (6). Image annotations report pixel errors (ID range across dataset: 5 *−* 63 px; OOD range: 6 *−* 41 px). **e**, Recording-level normalized errors for all facial landmarks and pupil landmarks alone. ID–OOD comparisons used two-sided Mann–Whitney U tests (*P* = 0.06 and 0.08, respectively). **f**, Example pupil contours and area traces from RodeOFlow, Facemap and manual annotations. **g**, Pupil area RMSE before and after smoothing, normalized to human inter-rater error (dashed line; *n* = 35 matched recordings). Pairwise comparisons were assessed using two-sided paired Wilcoxon signed-rank tests: RodeOFlow versus Facemap, raw, *P* = 5.82 *×* 10^*−*11^; RodeOFlow versus Facemap, smoothed, *P* = 5.82 *×* 10^*−*11^; RodeOFlow raw versus smoothed, *P* = 1 *×* 10^*−*10^; and Facemap raw versus smoothed, *P* = 5.78 *×* 10^*−*7^. Comparisons with human-level error were assessed using one-sample t-tests: RodeOFlow raw, *P* = 0.04; RodeOFlow smoothed, *P* = 0.16; Facemap raw, *P* = 5.52 *×* 10^*−*10^; and Facemap smoothed, *P* = 2.16 *×* 10^*−*9^. **h**, Residual pupil-tracking jitter after subtraction of a 31-frame rolling median. Statistical significance was assessed using a two-sided paired Wilcoxon signed-rank test, *P* = 2.91 *×* 10^*−*11^. **i**, Reported processing time per video. Statistical significance was assessed using a two-sided paired Wilcoxon signed-rank test (*P* = 7.74 *×* 10^*−*8^, *n* = 46). **j**, Example eyelid configurations and blink detection precision in ID and OOD recordings (Mann–Whitney U test, *P* = 0.16). **k**, Horizontal and vertical pupil centroid trajectories; red segments mark detected rapid horizontal movements, highlighted intervals correspond to the example images shown above. Points and connecting lines in g–i show matched observations, different colours represent different IBL laboratory sources. Box centres indicate medians and boxes in the interquartile range. \**P <* 0.05, \*\**P <* 0.01, \*\*\**P <* 0.001.

RodeOFlow first applies supervised keypoint labelling to 13 face landmarks and 15 body landmarks. From these, pupil dynamics including saccades and eyeblinks are derived from face videos and gait kinematics from body videos. To overcome single-keypoint failures to accurately capture orofacial movements, we use keypoint-supported automated facial segmentation and then apply dense optical flow to these facial regions. This allows RodeOFlow to accurately capture validated high-fidelity orofacial movements such as whisking and sniffing using widely available standard camera setups. We have packaged RodeOFlow as an open-source Python toolbox that can be easily installed and run in batch-mode on Linux, Mac, or Windows systems to yield corresponding HDF data frames (Fig. S1).

To enable precise pupil tracking and derive critical facial landmarks, we have trained and made publicly available both DLC (7) and LP (8) facial keypoint models using 13 relevant facial points, among them six points to define the pupil outline (Fig. 1b, c). These models have been trained on 1,000 frames of 50 videos from 8 independent research groups to achieve a high level of generalizability, even under difficult lighting conditions such as under two-photon illumination (Fig. 1d). To quantify this, we compared pixel errors in validation datasets from videos the models were trained on (“in-distribution”, ID) as well as the publicly available dataset from the International Brain Laboratory consortium (6) whose data was not used for training our model (“out-of-distribution”, OOD). We find relatively low pixel errors in both types of data, with no significant difference between the two (median all parts ID: 22 px, OOD: 27 px; pupil only ID: 5 px; OOD 8 px; Fig. 1e Fig. 1e), outperforming other publicly available keypoint models such as DLC’s “SuperAnimal-Quadruped” (15) (Fig. S11a–c).

One of the most important facial features indicative of active visual sampling and arousal state in head-fixed animals is the pupil (16, 17). One of the most widely used toolboxes for pupil size estimation is Facemap (10, 18) which uses pixel contrasts to estimate pupil size, relying on manual user input to define intensity thresholds and to manually remove corneal reflections for each video individually (18). RodeOFlow, in contrast, uses six keypoints describing the pupil circumference to automatically estimate pupil size without additional user input (Fig. 1f). When comparing both approaches against expert-label ground truth pupil data in OOD data, we find that RodeOFlow pupil size estimates show significantly lower error rates, both when taking the raw signals as well as after applying smoothing filters (Fig. 1g), also when compared against DLC’s “mouse_pupil_vclose” model (15) (Fig. S1d–f). Importantly, after applying smoothing, RodeOFlow pupil size estimates did not significantly differ from expert labels, thus achieving expert-level pupil size estimation in OOD data without additional user input (Fig. 1dg). Similarly, we found that pupil jitter is significantly lower when running RodeOFlow compared to Facemap (Fig. 1h). We also measured the time spent loading videos into the Facemap GUI and adjusting parameters for each video and found that, across three users and 46 IBL videos, the average time exceeded 90 seconds per video, while entering RodeOFlow commands in terminal batch-wise resulted in an average of 15 seconds of manual effort per video (Fig. 1i). RodeOFlow can thus be used to reliably track pupil dynamics with minimal user input (Supplementary Video 2).

Head-fixed mice occasionally blink spontaneously (19), and corneal air puffs reliably evoke eyelid closure (20); such events can disrupt conventional pupil tracking algorithms. To capture these events and mask pupil size estimates during these time points, RodeOFlow faithfully reports eyeblinks based on the distance between the two eyelid points (Fig. 1j). Head-fixed mice also exhibit spontaneous saccade-like shifts in eye position in the absence of experimentally presented visual targets (21), while salient sensory stimuli can elicit directionally biased gaze shifts (22). Tracking pupil position alongside pupil diameter therefore captures both pupil-linked arousal dynamics and rapid changes in gaze. RodeOFlow captures these events as rapid accelerations of the pupil centroid’s x position (Fig. 1k; Supplementary Video 2). Other tracked keypoints such as the mouth can be used to infer licking events, as validated by synchronous lick spout recordings (Fig. S2).

### RodeOFlow combines dense optical flow with dimensionality reduction techniques to segment face regions

Fast oscillating orofacial movements such as sniffing and whisking play important roles as mice are navigating head-fixed behavioural tasks (23–26). To test if currently available methods allow the extraction of such fast, oscillating signals from standard camera tracking setups, we simultaneously recorded the mouse face with IR lighting at 100 Hz, while positioning an airflow sensor next to the nose (Fig. 2a). We then used Facemap (10) to track three nose keypoints and motion energy (Fig. 2b). Although airflow recordings showed clear 6–8 Hz oscillations corresponding to inhalation–exhalation cycles (3, 25), these rhythms were not faithfully captured by Facemap-derived keypoint trajectories or motion energy signals, nor by our own keypoint-tracking approach (Fig. 2c) or face-rhythm (Fig. S2). Keypoint tracking likely fails because the comparatively small displacements along facial regions combined with high contrast ambiguity cause a higher rate of jitter compared to real movement. Motion energy likely fails because any pixel intensity changes will result in value increases, regardless of lighting changes or specific movement directions.

**Figure 2.**
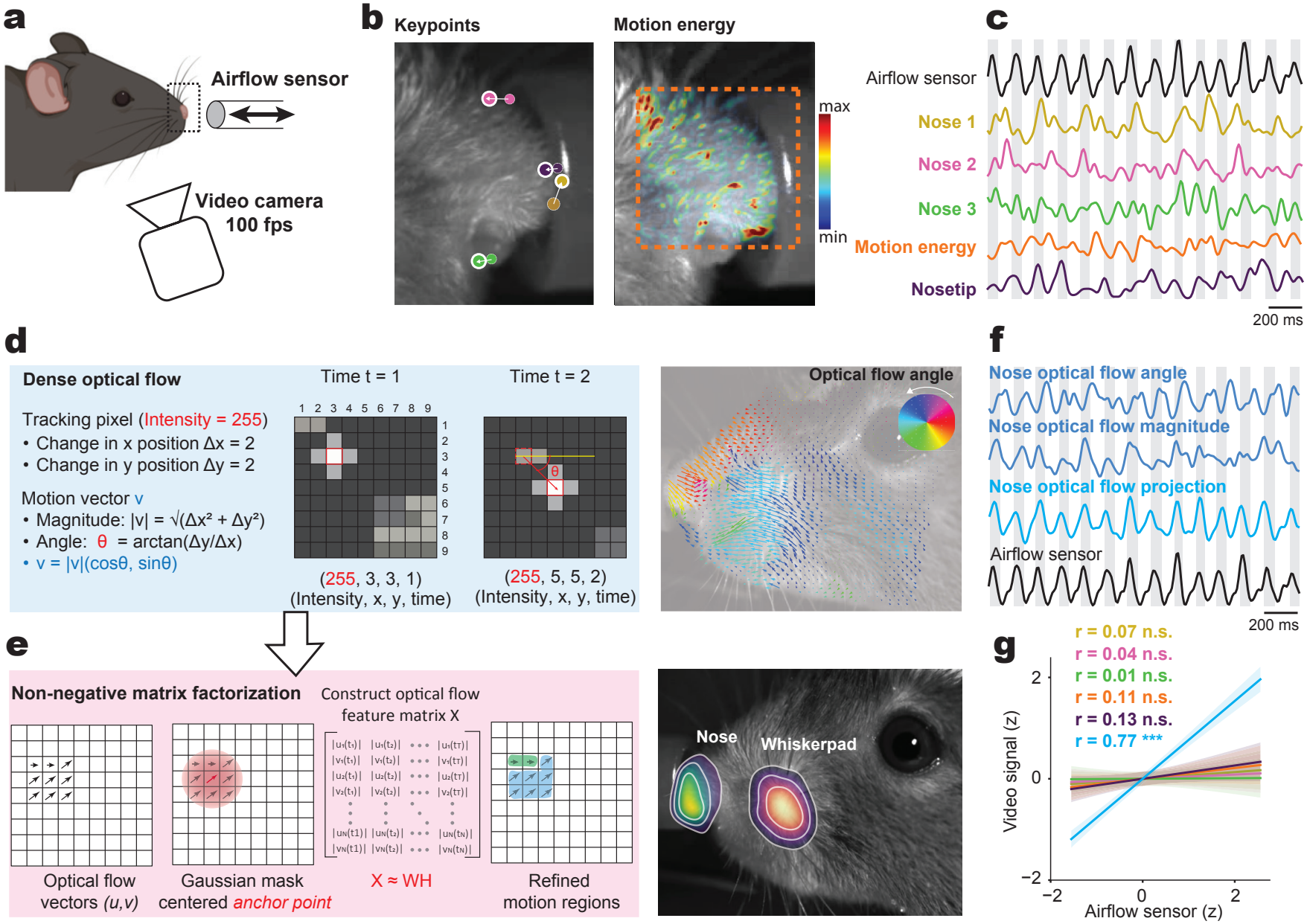
RodeOFlow leverages dense optical flow to estimate global orofacial movements and landmark-constrained matrix factorization for automatic facial segmentation. **a**, Simultaneous facial video and nasal airflow recording at 100 fps. **b**, Example frame-to-frame displacement of RodeOFlow’s nosetip keypoint (purple), three automatically detected Facemap nose keypoints (mustard, magenta, light-green) and a motion energy map; the dashed orange rectangle marks the manually selected nose region. **c**, Airflow and the corresponding keypoint (*xy* displacement) and motion energy traces. **d**, Dense optical flow schematic and an example facial vector field. Vector length represents displacement magnitude, and colour represents direction. **e**, Anatomically initialized facial segmentation. Gaussian priors centred on keypoint-derived anchors initialize NMF of absolute horizontal and vertical flow components; fitted components define discrete regions. Automatically segmented example nose and whiskerpad components are shown on the right. **f**, Regional nose optical flow angle, magnitude and signed principal axis projection aligned with airflow. **g**, Relationship between z-scored airflow and the video readouts in the illustrated recording. Colours identify the four keypoints, motion energy and nose DOF projection; Pearson correlation coefficients are shown; significance was assessed using two-sided Pearson correlation tests. n.s. not significant, \*\*\**P <* 0.001.

An alternative approach to tracking movement can be found in optical flow computer vision algorithms (27, 28). Dense optical flow (DOF) estimates frame-to-frame motion by assigning a two-dimensional displacement vector to every pixel based on local changes in image intensity (27) (Fig. 2d). Classical DOF implementations, including Gunnar–Farnebäck (29) and Dense Inverse Search (DIS) (30), estimate displacement vectors from spatiotemporal intensity gradients. We found that both algorithms yielded comparable movement estimates for both nose and whiskerpad dynamics (Fig. S3a,b) under reasonable computation times: a standard definition video was computed at approximately 130 frames per second using a GPU (Nvidia A100) and the Farnebäck algorithm, and at 60 frames per second using a laptop CPU and the DIS algorithm (Fig. S3c; Tables S1 and S2).

While DOF allows the assignment of movement vectors across the spatial dimensions of an entire video frame, it cannot distinguish between different biologically meaningful face regions such as nose, whiskerpad, or mouth (see (14)). One approach to resolve this would be manual segmentation by drawing ROIs for each individual video (10). This approach is labour-intensive and can be inconsistent and imprecise. To increase reproducibility and reduce manual labour, we developed an automated facial segmentation approach in which the previously described keypoint models (Fig. 1) define identified facial points of interest and non-negative matrix factorization (NMF) decomposes their motion into spatiotemporal components (31). In brief, we generate “anchor points” based on time-averaged keypoint positions, centred on the nosetip, whiskerpad centre, cheek, and mouth. We then use these anchor points as seeds for NMF. NMF decomposes a non-negative data matrix into a set of additive low-dimensional spatial and temporal components. By seeding components on these anchor points, we obtain gradient maps of spatiotemporal components corresponding to biologically plausible facial regions. Using this approach, we obtained an accurate, camera angle-independent, and automated facial segmentation for nose and whiskerpad (Fig. 2e; Supplementary Video 3), as well as mouth and cheek (Fig. S3d) regions. After calculating the average DOF vectors across the nose region, we found close alignment (*r* = 0.77) of the extracted signal with the synchronized airflow sensor signal, while other approaches did not show significant correlations with airflow (Fig. 2f,g; Supplementary Video 3). This suggests that our combined approach of DOF with keypoint-seeded NMF-based facial segmentation presents a promising automated strategy to overcome the limitations of keypoint or motion energy-based orofacial movement tracking in head-fixed mice, which we have further validated in the following.

### RodeOFlow faithfully captures sniffing dynamics without specialized camera setups

Mice use nasal respiration both for basal breathing and for actively sampling their olfactory environment through sniffing. Although respiratory frequency varies continuously with behavioural state, frequencies of approximately 3 *−* 5 Hz are typical of quiet respiration, whereas activity above approximately 5 *−* 6 Hz is commonly associated with active sniffing (3, 25). Nasal airflow measurements resolve inhalation and exhalation whose timing and duration depend on behavioural and vigilance state (32). Respiratory dynamics are accompanied by rhythmic orofacial movements: in rodents, dorsoventral nose movements are phase-locked to the respiratory cycle, with opposing displacement directions occurring during different respiratory phases (33).

To assess whether respiration-related nose movements can be captured from video, we performed synchronous recordings of nasal airflow and 60 fps infrared whole-face videos (Fig. 3a). DOF was computed across the face, and the resulting flow vectors were spatially averaged within the segmented nose region. The frame-wise two-dimensional DOF vectors were decomposed into horizontal and vertical components and projected onto their dominant movement axis, identified by principal component analysis (PCA) across frames, to obtain a signed one-dimensional nose motion signal (Fig. 3b). This enables RodeOFlow to identify the dominant axis of motion across different camera angles. The resulting DOF projection exhibited rhythmic fluctuations closely resembling the simultaneously recorded airflow signal (Fig. 3c; Fig. S4a; Supplementary Video 3) and showed prominent spectral overlap with the airflow-derived respiratory frequency range (6.7 *−* 9.5 Hz; (Fig. 3d)). To determine whether DOF can be used to estimate respiratory dynamics across both types of respiration, respiratory frequency was estimated independently from the airflow signal and the nose DOF projection. Representative traces showed slower DOF oscillations during airflow-defined breathing and faster oscillations during sniffing (Fig. 3e). Across recordings, airflow-defined breathing (*<* 6 Hz) and sniffing (*≥* 6 Hz) epochs showed corresponding low- and high-frequency DOF distributions that closely overlapped with the airflow-derived frequency distributions (Fig. 3f). Quantitatively, median DOF-derived frequency closely tracked airflow-derived frequency across approximately 3 *−* 10 Hz, approaching the line of identity across both respiratory regimes (Fig. 3g). We also found that changes in respiratory frequency estimated from RodeOFlow’s nose DOF more closely matched those measured from airflow than did estimates from face-rhythm (Fig. S12). Beyond correlations in the frequency spectrum, we wanted to understand if RodeOFlow’s DOF implementation can be used to extract respiratory phases and, thus, the timing of inhalation and exhalation. Aligning DOF and airflow amplitudes to the airflow-derived inhalation peak revealed closely aligned dynamics that are significantly greater than predicted by chance (Fig. S4b,c) and offset by approx. 19 ms (IQR, 8 *−* 30 ms), such that airflow inhalation peaks slightly before nose motion projection maxima captured by DOF (Fig. 3h).

**Figure 3.**
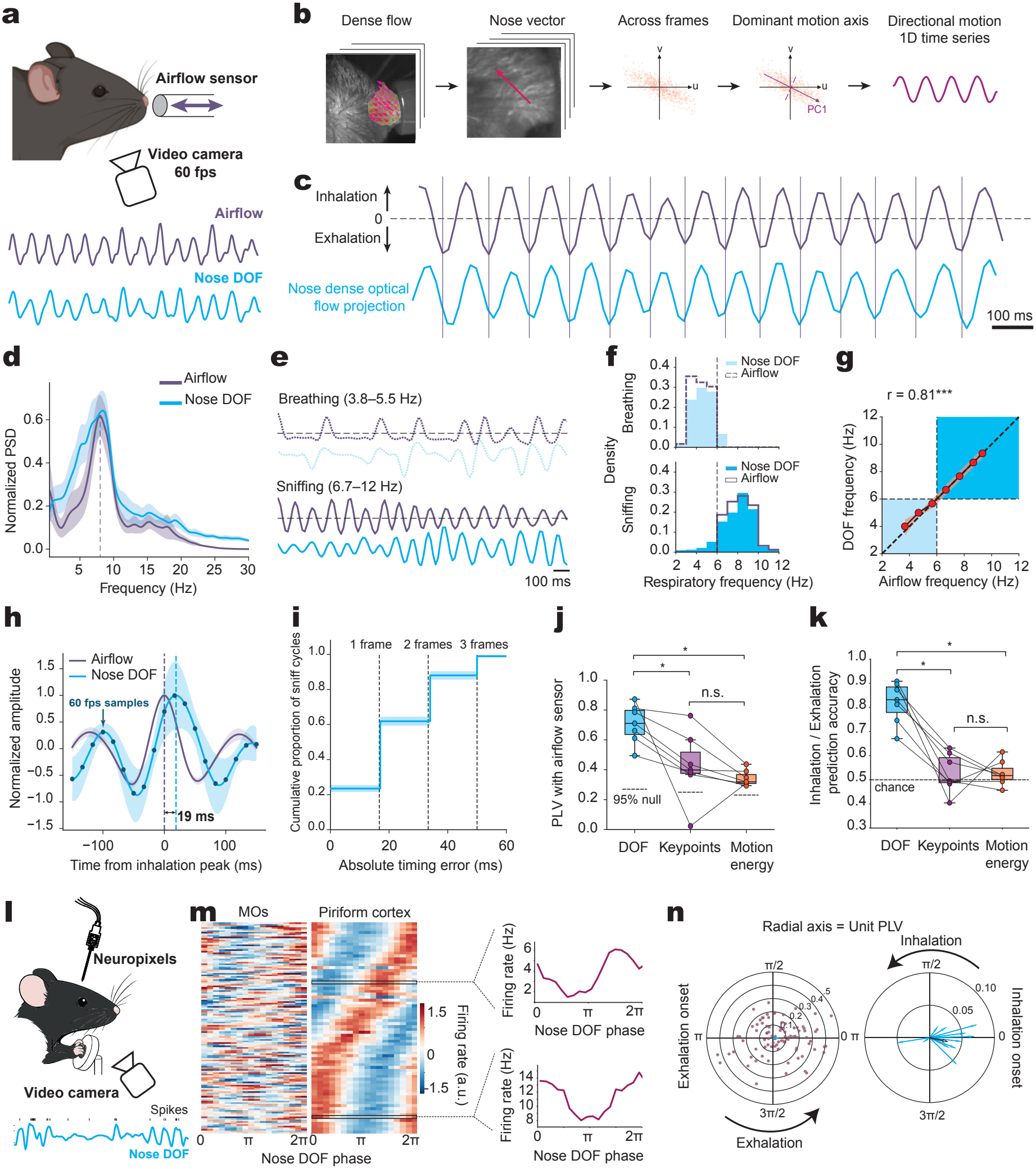
RodeOFlow nose motion captures respiratory dynamics and respiration-related neural activity. **a**, Schematic of synchronized airflow and facial video recording, with example traces. **b**, Workflow to extract signed nose motion signal. DOF is averaged across the automatically segmented nose region. Each data point represents the mean horizontal and vertical flow vector from one frame; projection onto the dominant PCA axis gives a one-dimensional time series. **c**, Airflow and nose motion across respiratory cycles; vertical lines mark exhalation maxima. **d**, Normalized power spectral densities (PSD) of airflow and nose motion. **e**, Examples of low-frequency breathing and high-frequency sniffing. **f**, Frequency distributions in windows classified from airflow as breathing (*<* 6 Hz) or sniffing (*≥* 6 Hz). **g**, Video-derived versus airflow-derived frequency; the diagonal indicates equality and dashed lines the 6 Hz boundary. Significance was assessed by two-sided Pearson correlation. **h**, Nose motion aligned to airflow inhalation peaks. Dots indicate 60 Hz video samples; the illustrated interpolated peak delay is 19 ms. **i**, Cumulative distribution of cycle-level absolute timing errors, with one-, two- and three-frame reference lines. **j**, Phase-locking values (PLV) between airflow and the three video readouts. Dashed horizontal marks indicate the 95th percentile of group-level null distributions generated from 10000 phase-randomized surrogate video signals. **k**, Held-out inhalation/exhalation classification accuracy using airflow-defined half-cycles; the dashed line indicates chance. Lines in j,k connect matched recordings. Statistical tests for both j and k: Friedman test followed by two-sided paired Wilcoxon signed-rank tests with Holm correction; \**P*_Holm_ *<* 0.05, n.s., *P*_Holm_ = 0.22 and *P*_Holm_ = 0.84, respectively. **l**, Application to IBL Neuropixels and facial video recordings, with sample traces below. **m**, Cycle-dependent activity in secondary motor cortex (MOs) and piriform cortex, with averaged tuning curves of example units. Unit order was determined from even trials according to the preferred Nose DOF phase and applied unchanged to independently calculated odd-trial tuning curves. **n**, Circular summaries of neural timing. Left, preferred phases of significantly phase-tuned units from one recording, with radial position indicating unit PLV. Right, one population vector per session, calculated as the circular mean of unit preferred phases weighted by their PLV. Angular position denotes preferred phase relative to the respiratory cycle. Session-level preferred phases show significant phase concentration (Rayleigh test, *R* = 0.6, *z* = 3.6, *P* = 0.023, *n* = 11 sessions). \**P <* 0.05, \*\*\**P <* 0.001.

To assess the consistency of this relationship across individual respiratory cycles, we quantified the distribution of cycle-by-cycle peak delays, which had a median of one video frame (16.7 ms) in each of the seven recordings (Fig. 3i). In line with these observations, we found airflow and DOF signals phase-locked significantly more than would be expected by chance and compared to keypoint or motion energy approaches (Fig. 3j; Fig. S4d,e). This allowed RodeOFlow to predict inhalation and exhalation cycles with a median 82% accuracy, while alternative keypoint or motion energy approaches failed to predict above chance levels (Fig. 3k). To assess the sensitivity of these estimates to video quality, we systematically reduced image resolution (Fig. S5a-c), applied Gaussian blur (Fig. S6a-c), and reduced video frame rate (Fig. S7a-c). Phase locking values remained above the surrogate null threshold down to approximately 50 pixels video width, a Gaussian blur *σ* of 50 pixels, and was largely preserved when the respiratory frequency bands remained below the Nyquist limit. Beyond this limit, frequency estimation errors increased and closely followed those obtained by downsampling the airflow signal itself (Fig. S7c).

To illustrate the utility of such video-derived respiratory read-out for neural recordings without direct respiration measurements, we next applied RodeOFlow’s nose DOF motion analysis to face recordings simultaneously acquired with Neuropixels recordings from the publicly available IBL Brain-wide Map dataset (6) (Fig. 3l). We ran our RodeOFlow pipeline across these OOD videos containing neural activity data from either secondary motor cortex (MOs) or the olfactory piriform cortex (PIR). Sorting individual units by their preferred DOF-derived respiratory phase revealed an ordered cross-validated population-level phase representation in PIR but not MOs (Fig. 3m). Across the population, spike–DOF phase locking was markedly stronger for the observed temporal alignment than after circularly shifting DOF phase relative to the spike trains across the recording (Fig. 3n, left).

Across animals, 379 PIR units were recorded, of which 316 (83.4%) exhibited a significant phase preference, exceeding their corresponding unit-wise circularly shifted null distribution after correction for multiple comparisons (Fig. 3n, right). Across PIR recordings, spike–phase locking was stronger and a greater proportion of units showed significant phase locking when phase was estimated from RodeOFlow’s nose DOF than from Facemap-derived nose motion (Fig. S13b). Together, these results demonstrate that DOF-derived respiratory dynamics can reveal respiration-related modulation of neural activity in datasets lacking dedicated respiratory measurements.

### RodeOFlow faithfully captures whisking dynamics

Another type of orofacial movement is whisking: the rhythmic protraction and retraction of the mystacial vibrissae at the lateral whiskerpads. It plays an important role in the somatosensory exploration of the environment, particularly in rodents (34). Because whisking remains difficult to quantify without specialized high-speed recording equipment, we aimed to test whether RodeOFlow can recover such fast, bidirectional facial movements. We generated a ground truth dataset by manually tracking identifiable whiskerpad follicles and compared the resulting displacement trajectories with RodeOFlow’s DOF, Facemap keypoints and motion energy (Fig. 4a,b; Supplementary Video 3). RodeOFlow-derived whiskerpad motion closely followed the manually annotated trajectories and showed stronger correspondence with ground truth in both phase locking and Pearson correlation than alternative video-derived representations, with median phase locking values around 0.92 and correlation values around 0.9 (Fig. 4c–e). Again, we quantified the robustness of this approach against different video qualities and found strong phase-locking of estimated whisking with ground truth whisking down to approximately 50 pixels video width (Fig. S5a,d,e), Gaussian blurring of 40 pixels (Fig. S6a,d,e), and temporal sampling down to the Nyquist limit (Fig. S7d-f).

**Figure 4.**
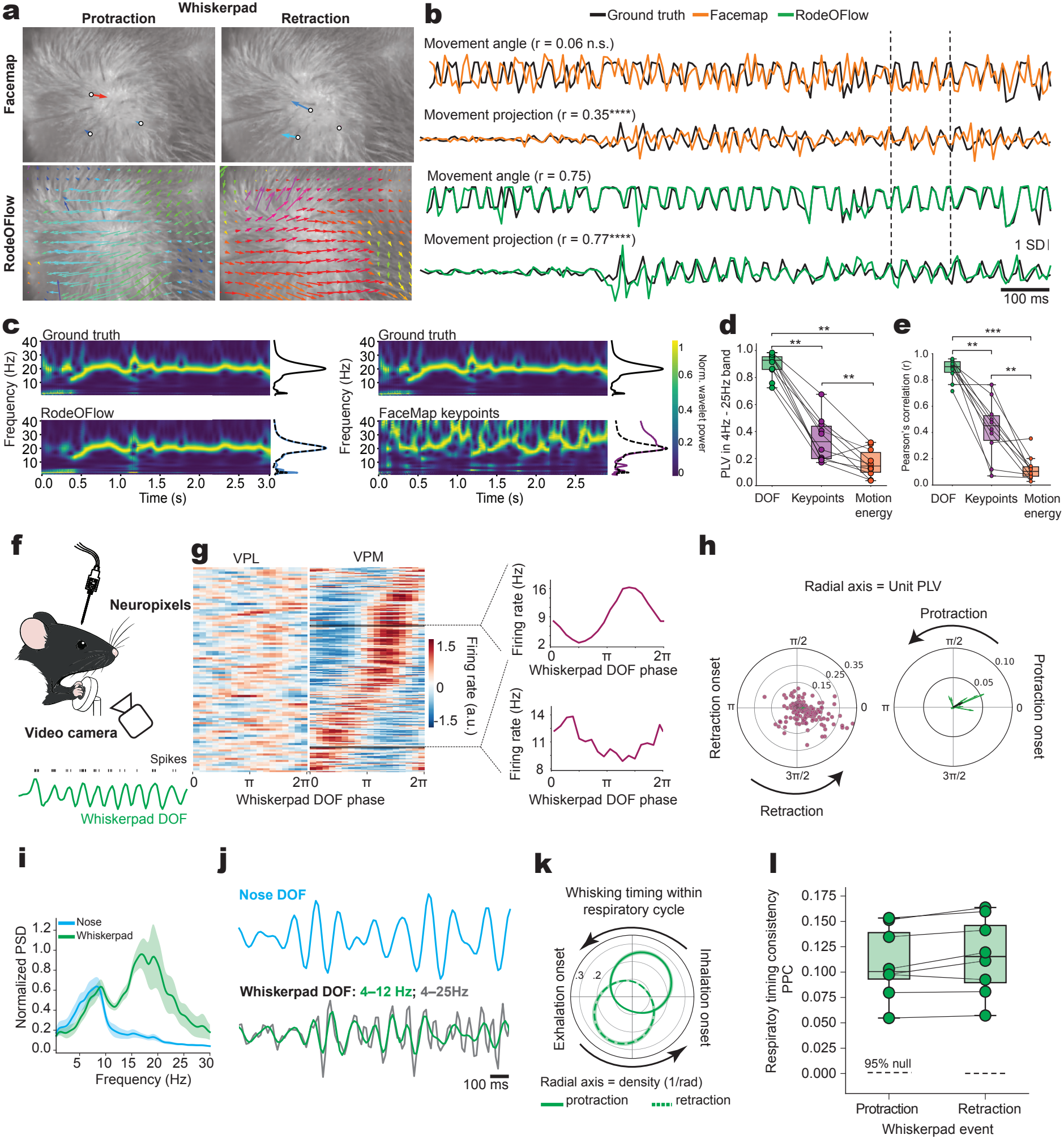
RodeOFlow resolves whiskerpad dynamics, its relationship to neural dynamics and respiration–whisking coordination. **a**, Example protraction and retraction frames with Facemap keypoint displacements (top) and RodeOFlow vectors (bottom). **b**, Averaged movement angle and signed projection traces compared with manual follicle tracking. Dashed lines identify the frames shown in a; correlations with the reference are indicated. **c**, Time–frequency representations of manual tracking and the corresponding RodeOFlow (left) or Facemap (right) estimates, with marginal spectra. **d**, Phase locking values (PLV) with the manual reference in the displayed 4 *−* 25 Hz band. **e**, Pearson correlation with the manual reference. Connected points in (**d**,**e**) identify matched recordings. **f**, Schematic of application to IBL Neuropixels recordings, with sample traces below. **g**, Cycle-dependent activity in ventral posterolateral (VPL) and ventral posteromedial (VPM) thalamic nuclei, with averaged tuning curves of example units. Unit order was determined from even trials according to the preferred Whiskerpad DOF phase and applied unchanged to independently calculated odd-trial tuning curves. **h**, Circular summaries of neural timing. Left, preferred phases of significantly phase-tuned units from one recording, with radial position indicating unit PLV. Right, one population vector per session, calculated as the circular mean of unit preferred phases weighted by their PLV. Angular position denotes preferred phase relative to the respiratory cycle. Session-level preferred phases show significant phase concentration (Rayleigh test, *R* = 0.76, *z* = 7.03, *P* = 0.0003, *n* = 12 sessions). **i**, Normalized nose and whiskerpad power spectral densities (PSD). **j**, Simultaneous nose motion and whiskerpad motion; grey shows the broader whiskerpad signal (4 *−* 25 Hz) and green its slow component (4 *−* 12 Hz). **k**, Respiratory cycle positions during slow whiskerpad protraction peaks (solid green line) and retraction peaks (dashed green line). Angle denotes respiratory timing and radius probability density (1/rad). **l**, Pairwise phase consistency (PPC) of the respiratory cycle positions sampled in k. Each point is a recording; lines connect protraction and retraction measurements (*n* = 8 matched recordings). Boxes show median and interquartile range; whiskers extend to the most extreme observations within 1.5 interquartile ranges. Horizontal null masks derive from the circular-shift distribution. Shading in i and k represents the across-recording s.e.m. ns: not significant, \*\**P <* 0.01, \*\*\**P <* 0.001.

To assess the physiological relevance of RodeOFlow-derived whisking phase estimates and to showcase RodeOFlow’s usefulness for interpreting neural data, we again used RodeOFlow on OOD IBL camera data and Neuropixels recordings of thalamic brain regions (6) (Fig. 4f). In line with previous work (35), we found that individual neurons’ spike rates in the ventral posterior medial (VPM) but not the ventral posterior lateral (VPL) thalamic nucleus were strongly tuned to specific whisker phases (Fig. 4g). Across multiple recordings, we found a slight bias towards protraction onset (Fig. 4h), similar to what has been previously reported for primary somatosensory cortex (36). These findings provide independent evidence that RodeOFlow’s DOF approach captures biologically meaningful whisking phase information and demonstrate its usefulness for relating rapid orofacial dynamics to neural activity.

Whisking is coordinated with respiration in rodents: inhalation reportedly resets the whisking rhythm and 1:1 coordination occurs particularly during rapid sniffing (4, 37, 38). To assess whether RodeOFlow captures this relationship, we compared the spectral and temporal structure of nose and whiskerpad DOF signals. We found that whisking shows a bimodal frequency distribution with a slow whisking component around 6 *−* 12 Hz, similar to established respiratory frequencies (see Fig. 3d), and a fast whisking component around 14 *−* 22 Hz (Fig. 4i,j). This faster component was more prominent during sniffing than during breathing (Fig. S8a), consistent with previous observations of faster whisking during sniffing (4). Because the slow component overlapped with respiratory frequencies, we used the 4 *−* 12 Hz band to examine whisking timing within the respiratory cycle. In this band, RodeOFlow showed stronger phase locking to the manually tracked trajectories than did alternative video-derived representations (Fig. S8b). Maximum protraction occurred predominantly after inhalation onset and maximum retraction occurred after exhalation onset, with pairwise phase consistency exceeding the surrogate null for both events (Fig. 4k,l). Across the respiratory cycle, whiskerpad phase was most consistent in the slow band: continuous phase locking was strongest at a 1 : 1 whiskerpad-to-nose ratio in this band, whereas the fast whisking band (14 *−* 22 Hz) showed weaker locking that peaked at a 2:1 whiskerpad-to-nose ratio (Fig. S8c,d). We confirmed this phase relationship using simultaneously recorded nasal airflow as respiratory reference (Fig. 8e–g). Together, these results show that RodeOFlow recovers established relationships between whisking and respiration and resolves distinct patterns of coupling in the slow and fast whisking bands.

### RodeOFlow quantifies locomotor kinematics

Many head-fixed behavioural paradigms require mice to locomote through visually simulated environments displayed on screens or through tactile environments presented on spherical treadmills or textured belts (23, 26, 39, 40). Treadmill or running-ball displacement can be measured using optical sensors, providing accurate estimates of running speed and direction (23, 39, 41). However, mouse locomotion comprises coordinated, speed-dependent changes in individual limb trajectories, stride structure, interlimb phasing and whole-body movement that cannot be captured by velocity alone (42, 43). Resolving these features is important for interpreting neural activity during locomotion, as stride phase and limb kinematics are represented across motor cortex, striatum and cerebellum (44, 45). To quantify such locomotion and other non-facial body movements from a single side-view camera, we have trained and tested additional keypoint models using DLC (7) and LP (8). These models assign 15 keypoints to the mouse body, including 3 for each of the camera-facing legs (“near” in the following), one for each of the camera-averted legs (“far” in the following), three for the tail, and one each for the back, ear tip, nose, and mouth (Fig. 5a). We have trained these models on 1, 000 frames from 34 videos from 4 different labs and find that they generalize surprisingly well across different lighting and fixation conditions as well as camera angles (Fig. S9a). We batch-applied these models within the RodeOFlow framework to extract horizontal and vertical trajectories of body keypoints (Fig. 5b). To assess whether optically tracked paw movements captured the initiation of locomotion, we aligned paw motion to locomotion onset independently detected from an optical sensor capturing treadmill velocity. We find that movement even of the far paws can be reliably captured using this approach (Fig. 5c,d; Fig. S9b,c). Across recordings, movement of all four paws, including the far-side paws, preceded detectable treadmill motion, with median lead times ranging from 80 to 140 ms across paws (Fig. 5e). This temporal ordering is consistent with the paws initiating movement before physical displacement of the treadmill becomes detectable (24).

**Figure 5.**
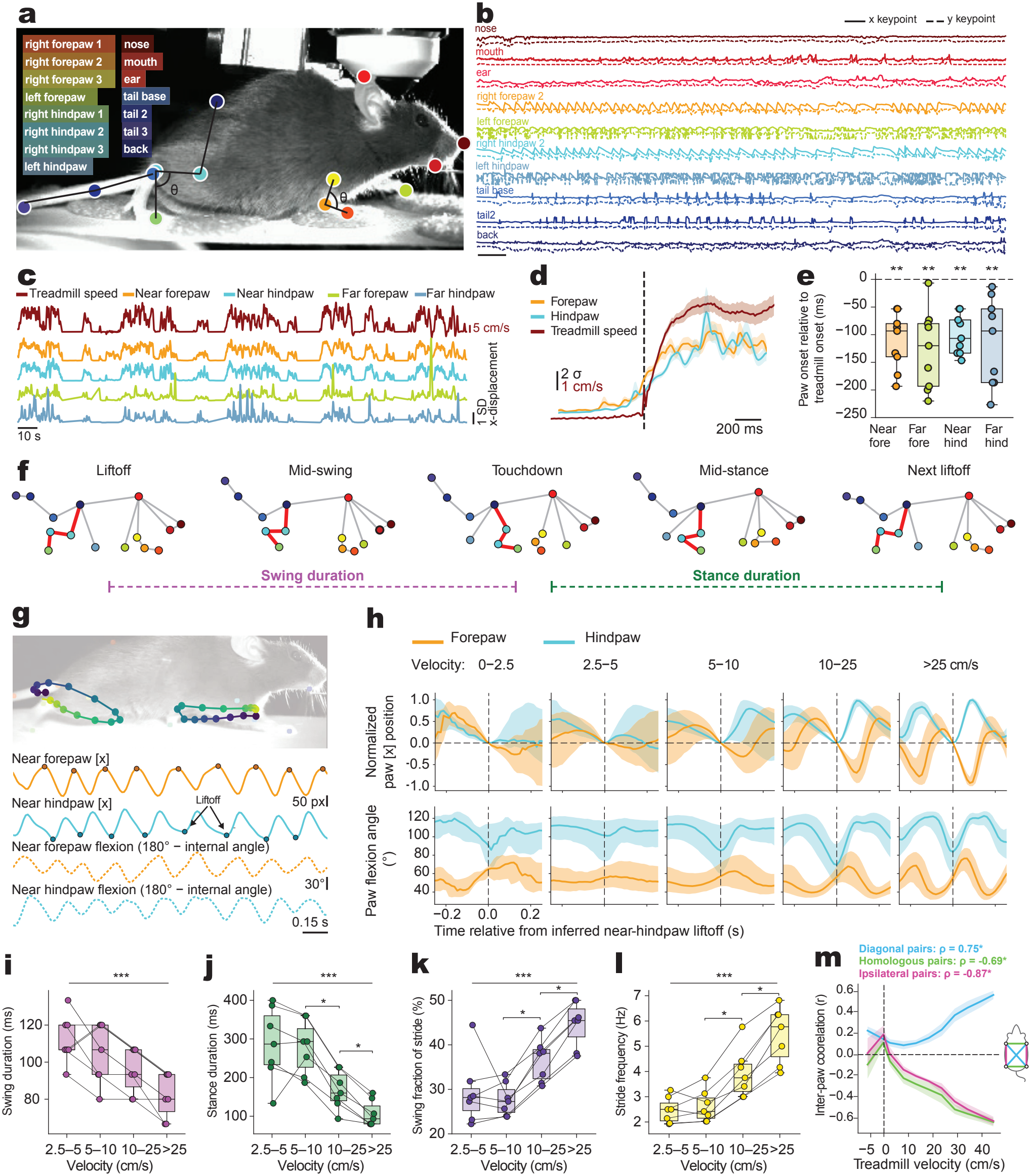
Speed-dependent gait kinematics and interlimb coordination of mice during headfixed treadmill locomotion. **a**, Fifteen tracked body keypoints and three-point paw angles. **b**, Example horizontal and vertical keypoint trajectories. **c**, Traces of synchronized treadmill speed and four paw motion displacement values along the x-axis. **d**, Near-paw motion aligned to treadmill locomotion onset. **e**, Paw onset latencies relative to treadmill onset; negative values indicate preceding paw movement. Latencies were tested against zero using one-sided Wilcoxon signed-rank tests with Holm correction across all four paws. **f**, Example configurations from inferred hindpaw liftoff through swing, touchdown and stance to the next liftoff. **g**, Paw trajectories and distal-limb flexion. Maximum horizontal near-hindpaw displacement indicates touchdown events; minimum displacement identifies inferred liftoff events. Flexion is 180^*°*^ minus the three-point internal angle. **h**, Forepaw and hindpaw displacement and flexion aligned to inferred near hindpaw liftoff across speed bins. Lines and shading show the median and interquartile range of aligned events in the example recording. **i**–**l**, Recording-level swing duration (**i**), stance duration (**j**), swing fraction (**k**) and stride frequency (**l**) across four locomotor speed bins (*n* = 8 matched recordings). Connected points denote recordings. Friedman tests assessed overall speed effects; planned adjacent-bin Wilcoxon tests were Holm-corrected within each measure. *n* = 8 recordings; swing duration, *P* = 0.0008; stance duration, *P* = 0.0002; swing fraction, *P* = 0.0002; stride frequency,*P* = 0.0001. **m**, Correlations between diagonal, homologous and ipsilateral paw trajectories as a function of treadmill velocity. Lines and shading show mean ± s.e.m. across recordings. Labels report mean within-recording Spearman *ρ* across positive-velocity bins (*n* = 9 recordings). Coefficients were tested against zero using exact two-sided sign-flip tests with Holm correction: diagonal, *P* = 0.0156; homologous, *P* = 0.0156; ipsilateral, *P* = 0.0117. ns: not significant,, \**P <* 0.05, \*\**P <* 0.05, \*\*\**P <* 0.001.

Based on these paw trajectories, RodeOFlow segments locomotion into individual stride cycles. Consecutive body-distal minima along the horizontal trajectory of the near hindpaw were used as inferred liftoff events, with the intervening body-proximal maxima defining inferred touchdown, separating each stride into swing and stance phases (Fig. 5f,g). Alignment of paw displacement and distal limb flexion to hindpaw liftoff revealed increasingly pronounced and temporally compressed limb trajectories with increasing locomotor velocity (Fig. 5h). Quantification of stride timing confirmed a strong speed dependence of gait kinematics: Swing and stance durations decreased with increases in velocity, while the swing fraction of strides and stride frequency significantly increased (Fig. 5i–m; Fig. S9d,e). Thus, faster locomotion was associated with compression of the gait cycle that was driven predominantly by shortening of stance rather than uniform scaling of swing and stance durations. Interlimb coordination also differed between different treadmill velocities: during forward locomotion, diagonal paw correlations increased with velocity (mean within-recording Spearman’s *ρ* = 0.75), whereas homologous and ipsilateral paw correlations decreased (*ρ* = *−*0.69 and *ρ* = *−*0.87, respectively) (Fig. 5m). Together, these analyses show that RodeOFlow resolves not only changes in locomotor speed, but also stride timing, limb kinematics and speed-dependent changes in inter-paw coordination from single side-view behavioural videos.

### RodeOFlow identifies pathological motor phenotypes from locomotor quantification

To assess whether RodeOFlow captures disease-related alterations in locomotion, we reanalysed a recently published dataset of head-fixed wheel-running recordings from wild-type (WT) and Huntington’s disease R6/2 model mice (46). The R6/2 mouse line is a well-established genetic model of Huntington’s disease with early locomotor deficits (47–49) (Fig. 6a). We found that RodeOFlow-extracted forepaw and hindpaw trajectories showed irregular movements in R6/2 mice, with less sustained rhythmic stepping at later disease stages (Fig. 6b). Aligning trajectories to inferred near-hindpaw liftoff revealed differences in horizontal paw movement and limb flexion between individual WT and R6/2 animals (Fig. 6c,d).

**Figure 6.**
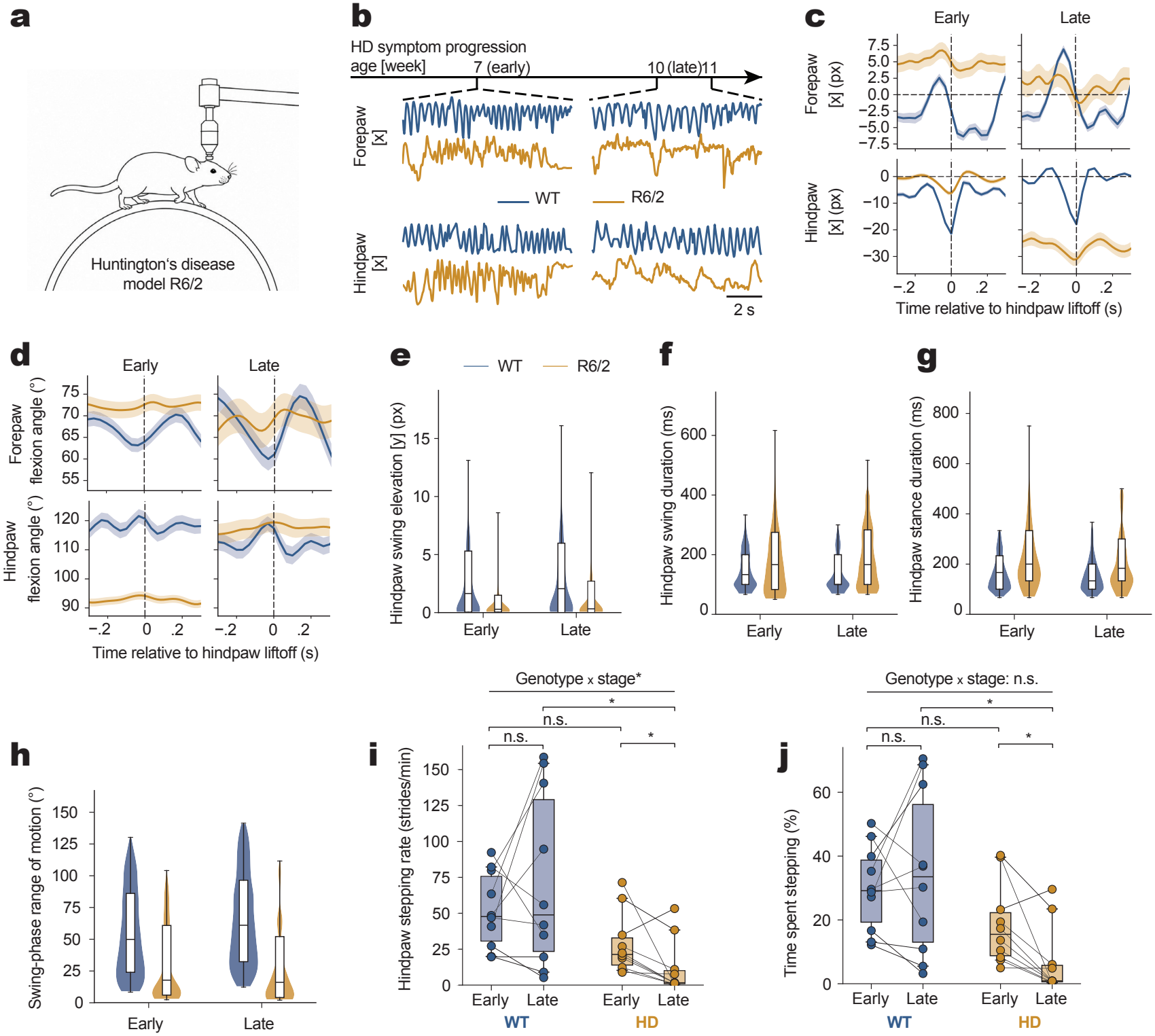
RodeOFlow quantifies progressive gait abnormalities in R6/2 Huntington’s disease mice. **a**, Head-fixed wheel-running configuration. **b**, Example horizontal forepaw and hindpaw trajectories from one WT and one R6/2 mouse recorded at early and late disease stages. Scale bar, 2 s. **c**,**d**, Horizontal paw position (**c**) and limb flexion angle (**d**), aligned to inferred near-hindpaw liftoff. Horizontal positions are centred on each recording’s mean. Lines and shading show mean ± s.e.m. across aligned events from the example recordings. Vertical dashed lines indicate inferred liftoff. **e–h**, Descriptive individual-stride distributions from the example mice: mean hindpaw swing elevation (**e**), inferred swing duration (**f**), inferred stance duration (**g**), and hindpaw angular range during swing (**h**). Swing elevation is the mean positive upward displacement relative to the median stance position within the same stride. Angular range is the difference between the 95th and 5th percentiles of the swing-phase flexion angle. Violin densities use the central 90% of observations; boxes show medians and interquartile ranges, with whiskers defined by the 5th–95th percentile limits. **i**,**j**, Complete hindpaw strides per minute of recording (**i**) and percentage of recording time occupied by complete strides (**j**), summarized by animal (10 WT and 10 R6/2 mice, each assessed at both stages). Coloured points represent mice; Coloured points represent mice; boxes show the interquartile range with median lines, whiskers extend to the most extreme observations within the 5th–95th percentile range. Grey lines connect measurements from the same mouse. Within-genotype stage comparisons used paired two-sided Wilcoxon signed-rank tests without multiplicity correction. Between-genotype comparisons used two-sided Mann–Whitney U tests with Holm correction across the two stages for each metric; late-stage adjusted P values were 0.028 (**i**) and 0.023 (**j**). Genotype-by-stage interactions were assessed using mixed ANOVA on log(1 + stepping rate) for i and stepping-time fraction for j (*P* = 0.0172 and *P* = 0.0602, respectively). \**P <* 0.05; n.s., not significant.

We characterized individual strides using mean hindpaw elevation during swing, and calculated swing and stance durations as well as the angular range of hindlimb flexion during swing. Swing elevation was measured relative to the median paw position during the stance phase of the same stride. On a trial-by-trial level within one mouse, we observed that stride distributions showed lower swing elevation, longer swing and stance durations, and reduced angular range in R6/2 compared to WT at both stages (Fig. 6e–h).

We then quantified stepping activity across the full cohort of 10 WT and 10 R6/2 mice. For each animal, we measured the number of completed strides per minute of recording (stepping rate) and the proportion of recording time occupied by those strides (stepping-time fraction). In R6/2 mice, median stepping rate decreased from 21.35 to 1.6 strides/min between the early and late stages, while median stepping-time fraction decreased from 17.2% to 1.1%. While both measures did not significantly differ between genotypes in the early disease stage, we found significant differences between R6/2 and WT mice at later disease stages (Fig. 6i,j). These analyses show that RodeOFlow quantifies both individual stride mechanics and animal-level changes in detected stepping activity.

### Slow whisking is coupled to respiration and stride in a locomotor state-dependent manner

Because RodeOFlow uniquely integrates orofacial movement tracking with locomotion, we aimed to use its outputs to clarify the complex relationship between respiration, whisking, and locomotor stride (Fig. 1a). Slow whisking has been previously reported to phase-lock approximately 1:1 with the stride cycle during locomotion (26). However, respiration also strongly changes with locomotor state, although its coupling to individual strides appears comparatively weak or inconsistent (50, 51). Given the close respiration-whisking coordination established above, we therefore asked whether apparent whisking-stepping coupling reflects a common dependence on locomotor state, an indirect relationship through respiration, direct stride-related modulation of whisking, or state-dependent combinations of these relationships (Fig. 7a).

**Figure 7.**
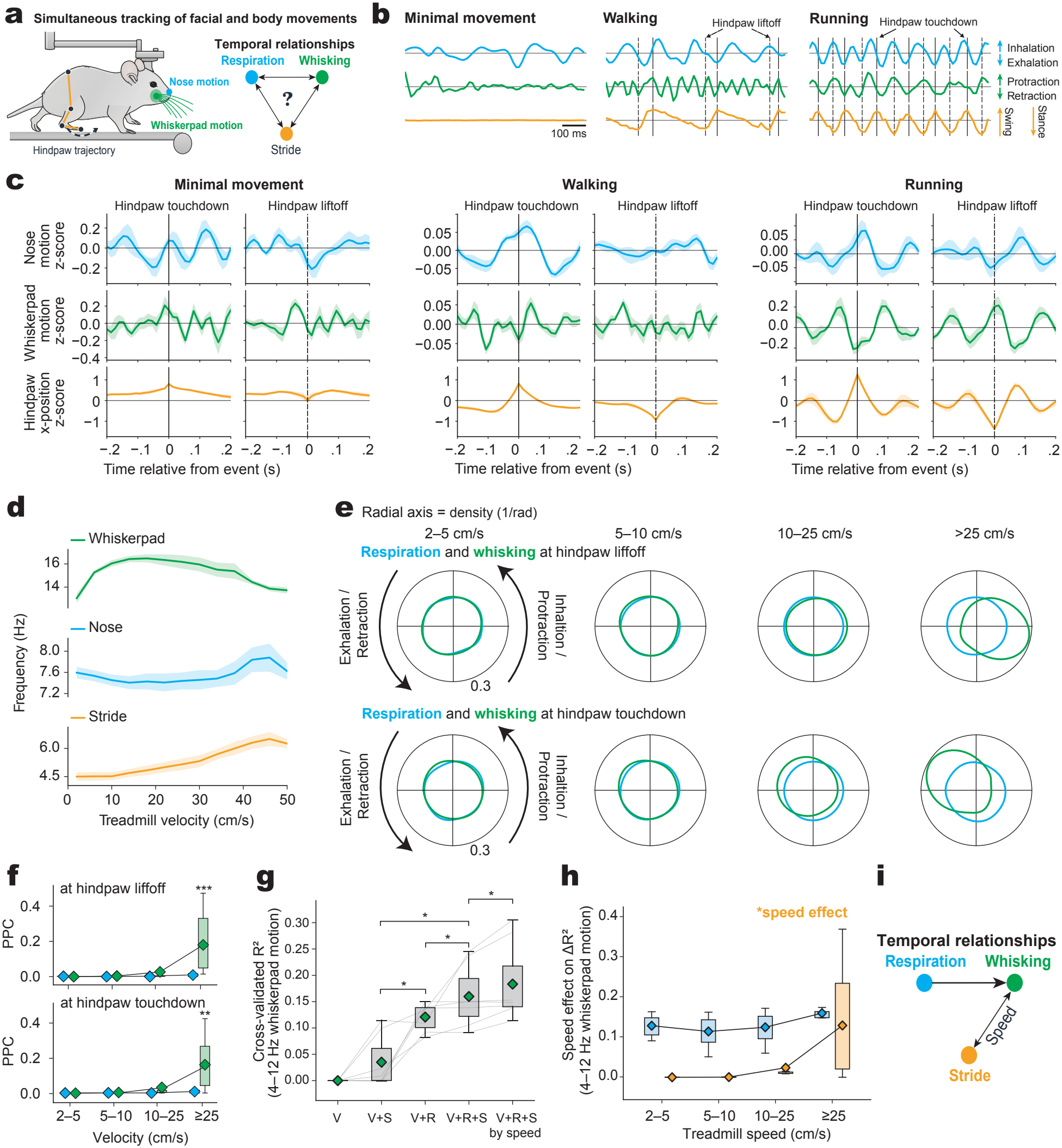
Respiration and stride phase jointly organize slow whisking in a locomotor state-dependent manner. **a**, RodeOFlow enables simultaneous facial and gait tracking to identify how stride, respiration, and whisking influence each other. **b**, Example nose DOF, whiskerpad DOF, and hindpaw traces during minimal movement, walking and running. Vertical markers identify inferred hindpaw liftoff and touchdown. **c**, Nose and whiskerpad motion and hindpaw position aligned to touchdown or liftoff within each illustrated locomotor state. **d**, Dominant whiskerpad, nose and stride frequencies as functions of treadmill velocity. **e**, Respiratory and slow whiskerpad cycle positions sampled at hindpaw liftoff (top) and touchdown (bottom), across four speed bins. Angle represents the relevant facial cycle; radius is probability density (1*/*rad), with uniform density 1*/*(2*π*). **f**, Corresponding recording-level pairwise phase consistency (PPC). Diamonds show means; boxes show the interquartile range. Whiskerpad PPC (4 *−* 12 Hz) showed significant velocity dependence for both liftoff and touchdown (permutation-based Friedman tests with Holm correction; liftoff, *P*_Holm_ = 0.0003, touchdown, *P*_Holm_ = 0.0075, *n* = 7). Asterisks indicate the overall effect of velocity across the four bins (\*\**P*_Holm_ *<* 0.01, \*\*\**P*_Holm_ *<* 0.001). **g**, Held-out *R*^2^ for ridge models containing velocity (V), stride timing (S), respiratory timing (R), both timing predictors, or speed-dependent timing coefficients. All models used the same five temporal folds and a 2 *s* exclusion buffer around each held-out block. Diamonds show means; boxes show the interquartile range; thin lines connect individual recordings (*n* = 7). Four planned within-recording model gains were evaluated using exact paired one-sided sign-flip test with Holm correction (\**P*_Holm_ *<* 0.05). **h**, Added respiratory and stride contributions, calculated in separately fitted speed bin models as *R*^2^(V + R + S) *−R*^2^(V + S) and *R*^2^(V + R + S) *−R*^2^(V + R), respectively. Points show mean *±* s.e.m. across *n* = 7 recordings. Speed effects were assessed using Friedman tests (Respiratory, *P* = 0.125; Stride, \**P* = 0.011). Post hoc paired comparisons with Holm correction showed greater stride contribution at *>* 25 cm/s than at 2 *−* 5 cm/s, 5 *−* 10cm/s, and 10 *−* 25cm/s (*P*_Holm_ = 0.031, 0.023, and 0.031, respectively). These models quantify additional predictive information conditional on the included variables. **i**, Scheme of temporal relationships between respiratory, whisking movements and locomotion. ns: not significant, \**P <* 0.05, \*\**P <* 0.01, \*\*\**P <* 0.001.

RodeOFlow allowed us to simultaneously track respiration, whisking and stride dynamics across locomotor states. We classified our data into spontaneous bouts of minimal movement (0 *−* 0.5 cm/s), walking (5 *−* 10 cm/s), and running (*>* 25 cm/s). Neither respiration nor whisking showed clear temporal locking while animals were moving only minimally. During walking or running bouts, however, inhalation appeared aligned with hindpaw touchdown but not liftoff (Fig. 7b,c). During running, whisking also appeared to lock to the stride cycle, with whisker retraction around hindpaw touchdown and protraction around hindpaw liftoff.

To investigate this relationship more closely, we next calculated dominant frequencies of these three behaviours in relation to treadmill velocity. Stride frequency increased with treadmill velocity, whereas respiratory nose movement was only minimally modulated. Whisking frequency showed an inverted U-shaped relationship with velocity, reaching its highest values at 5 *−* 25 cm/s and declining at higher speeds (Fig. 7d). To clarify the phase relationships of respiration and whisking for specific times within the stride cycle, we next calculated the distributions of respiratory (blue) and slow whisking (green) phases at either hindpaw liftoff or hindpaw touchdown across speed bins. We found stride modulation of whisking phase: in the fastest speed bin, hindpaw liftoff tended to co-occur with whiskerpad protraction and hindpaw touchdown to co-occur with retraction (Fig. 7e). Pairwise phase consistency (PPC) for slow whisking (4 *−* 12 Hz) varied with speed at both liftoff (*P*_Holm_ = 0.0003) and touchdown (*P*_Holm_ = 0.0075), with the highest values in the fastest bin; respiratory PPC remained close to zero across speed bins (Fig. 7f). This coordination was most pronounced in the 4 *−* 12 Hz whisking band (Fig. S10a,b) and was also evident when we, in turn, sampled stride phase at protraction and retraction onset (Fig. S10c). Thus, slow whisking was coordinated with hindpaw stepping most clearly at high speeds, in addition to our previously described coordination with respiration (Fig. 4j–l).

To separate these two contributions to slow whisking, we aimed to predict the slow whisk waveform from velocity, respiratory phase and stride phase using blocked cross-validated regression (Fig. 7g; Fig. S10d). Respiratory phase produced a substantially larger increase in predictive performance than stride phase alone, and adding respiration to a velocity-plus-stride model significantly improved prediction. Stride phase also provided a smaller but significant additional contribution after respiration was included. Finally, allowing phase relationships to vary with velocity produced a further modest improvement over the fixed-coupling model. Together, these results indicate that slow whisk dynamics are predominantly associated with respiratory phase, while retaining independent stride-related and velocity-dependent components.

We next examined whether the unique contributions of respiration and stride phase changed with locomotor speed. The contribution of respiratory phase after accounting for stride remained substantial across velocity ranges and did not significantly vary with speed (Fig. 7h). In contrast, the unique contribution of stride phase after accounting for respiration was significantly dependent on velocity. Stride-related information was close to zero at low velocities and increased during faster locomotion, with the *>* 25 cm/s condition exceeding each of the three lower-velocity bins. Thus, respiratory phase provided a relatively stable contribution to slow whisk dynamics across locomotor speeds, whereas stride-related information became increasingly prominent during high-speed locomotion. Together, these analyses from RodeOFlow output support state-dependent coordination among respiration, locomotion and whisking, without implying causal mediation by respiration (Fig. 7i).

## Discussion

We introduce RodeOFlow, an open-source Python toolbox for labour-efficient and accurate tracking of orofacial and locomotor behaviours from commonly used camera recordings in head-fixed mice. To achieve this, RodeOFlow leverages a combination of machine learning models with pretrained labels and computer vision tools, to derive biologically meaningful and highly accurate behavioural measurements with minimal user input. We demonstrate that RodeOFlow can automatically and reliably track pupil size at expert level, outperforming other currently available tools. We further show that RodeOFlow can reliably estimate respiratory (inhalation/exhalation) and whisking (protraction/retraction) dynamics as validated against analogue sensors and in line with related neural population data. We also find that RodeOFlow can accurately track gait kinematics to reveal quantitative phenotypes in a mouse model of Huntington’s disease. Using RodeOFlow’s unique integrated behavioural quantification, we lastly reveal locomotor state-dependent contributions of stride and respiration to whisking rhythms in head-fixed mice.

While markerless keypoint tracking algorithms such as DLC (7) or LP (8) have revolutionized behavioural neuroscience, these approaches by themselves cannot directly infer biological meaning and require considerable training data before reliably detecting relevant keypoints, especially when confronted with different camera angles / lighting settings. These difficulties have been sought to overcome by the introduction of DLC’s model zoo (15), including both quadruped body models and pupil models. We found neither of these models to track facial or pupil data points with sufficient accuracy against ground truth data. Instead, RodeOFlow incorporates both DLC and LP models that have been trained on around 2,000 frames from 80 videos across a wide range of recording settings to ensure maximum generalizability, while also giving users the option to further enhance these models with their own training data.

One of the most widely used forms of behavioural tracking while recording brain activity in head-fixed mice is pupil tracking. This is important because moment-to-moment variations in arousal and neuromodulatory state have been demonstrated to substantially alter spontaneous cortical activity, sensory encoding and behavioural performance (17, 52–54). Measuring the pupil makes it possible to quantify these otherwise hidden state fluctuations and distinguish them from locomotion and other movements. Despite the importance and ubiquity of pupil measurements in the neurosciences, we find that other commonly used tools such as Facemap (10, 18) or the DLC model zoo (15) show major weaknesses in terms of accuracy and manual effort when tested on publicly available IBL datasets (6). RodeOFlow, in contrast, achieves highly accurate and generalizable pupil tracking with minimal user input, even with inverted contrasts and on novel datasets. This is achieved through extensive training on videos from multiple laboratories spanning diverse recording conditions, including image resolution, illumination and camera angle. Instead of individual research groups each training their own pupil DLC models, RodeOFlow thus enables high-accuracy pupil tracking with minimal user effort.

Beyond pupil tracking, we find that keypoint approaches offered by DLC (7), LP (8) or Facemap (10, 18) also struggle to reliably track small and fast rhythmic movements such as sniffing or whisking. In such cases, low contrast, similarity to nearby points and small movement amplitudes appear to limit the separation of the signal from noise. RodeOFlow combines unlabelled movement data derived from NMF and DOF with pretrained keypoint models to derive biologically meaningful and accurate quantitative estimates of sniffing and whisking cycles, as validated by ground truth analogue sensor or manual labelling. In our comparisons, these rhythmic signals were not reliably recovered from Facemap’s motion energy or keypoint data.

RodeOFlow’s use of optical flow builds on earlier approaches to behavioural quantification. Conceptually similar approaches named FLOW-LOC and Block-Loc were previously proposed (28) and employ Farnebäck optical flow on head-fixed mouse videos to derive movement features. One major advantage of RodeOFlow is that movement components are immediately biologically interpretable because the unsupervised optical flow is paired with supervised keypoint models and NMF to identify facial regions, while FLOW-LOC and Block-Loc depend on post-hoc interpretation for each video. Another approach that employs optical flow to derive rhythms related to sniffing and whisking has recently been introduced: face-rhythm uses sparse optical flow to spectrally separate different facial rhythms in head-fixed mouse videos (14). However, we found that neither unsupervised segmentation nor manually drawn ROIs could recover airflow signals with the same fidelity as RodeOFlow, which focuses on quantifying anatomically defined movement signals, with respiratory measurements validated against airflow recordings and whiskerpad movements validated against manual tracking.

Classical approaches to respiratory monitoring include external temperature probes positioned near the nostril (3), thermal infrared cameras (55), or surgically implanted thermistors (32), while detailed whisker tracking has used high-speed imaging combined with trimming of surrounding whiskers (26). Such approaches depend on specialized and often expensive equipment (such as high-speed or thermal cameras) and invasive procedures that may interfere with behavioural tasks in virtual reality environments. RodeOFlow reduces this practical burden for analyses of respiratory and whisking rhythms.

Beyond orofacial behavioural quantification, RodeOFlow also offers a convenient solution to extract locomotor gait and other behavioural features, such as tail movements, from a single lateral camera view. As such, RodeOFlow shares common functionality with AutoGaita, LocoMouse or ALMA which, however, require users to perform prior independent keypoint tracking and assume moving animals that are not head-fixed, thus limiting their usefulness for simultaneous neural recordings (13, 43, 56). One of the major strengths of RodeOFlow is that a single side-view camera angle is sufficient for strong predictions of camera-averted limbs as evidenced by the comparisons to treadmill velocity or inter-paw correlations. This is powered in particular by LP’s capacity to predict correct keypoint positions even under partially occluded conditions (8). Using the resulting RodeOFlow outputs of stride information, we were able to extend previously described (46) locomotor deficits in R6/2 Huntington’s disease model mice and demonstrated that severe stepping phenotypes only appear around 10-11 weeks of age. These results open the door to discovering overlooked locomotor phenotypes in other models of neurological disorders using routinely acquired videos.

RodeOFlow’s unique combination of tracking facial and locomotor behaviours enables joint analysis of respiratory, whisking and stride dynamics. Previous studies have established that whisking and respiration are generated by distinct but interacting rhythm-generating circuits, with inspiration resetting the whisking rhythm (4). Their coordination varies with movement frequency and behavioural context (3– 5, 38). Whisking also changes with running speed, and its low-frequency component becomes more strongly coupled to strides during faster running (26). By contrast, respiratory rate can remain stable across treadmill trotting speeds, and breaths need not be phase-locked to strides (51). Yet, the relative predictive contributions of respiratory and stride phase to whisking have remained unclear. Our analysis reproduced the variable coordination of whisking and respiration, with whisker protraction tending to coincide with inhalation onset. Joint analysis further identified a speed-dependent predictive contribution of stride phase to slow whisking, most evident above 25 cm/s in our recordings. At lower running speeds, respiratory phase remained a strong predictor of the slow whisking cycle. Together, these findings suggest that respiratory and stride rhythms independently coordinate slow whisking, with the contribution of stride phase becoming more prominent during faster running. The observed tuning of thalamic neurons to whisking phase further illustrates how these measurements can support the interpretation of neural recordings.

Despite these advantages, RodeOFlow has several limitations. Its two-step quantification process, consisting of keypoint tracking followed by DOF estimation, is comparatively slow relative to simpler contrast-based approaches, benefits from GPU acceleration and does not currently support real-time quantification. While we see very close alignment with manually labelled whiskerpad movements, RodeOFlow’s optical flow measurements capture regional motion and cannot reliably infer changes in whisker setpoints or single-whisker activity, thus precluding analyses of active touch that require precise whisker positioning or identification of individual whisker–object contacts. Furthermore, RodeOFlow does not currently aim to provide users with discrete behavioural states like VAME (57) or MoSeq (58), although future versions may well classify the multitude of RodeOFlow outputs to infer discrete unsupervised behavioural states. Another potential extension is heart-rate estimation from micro-movements of relatively stationary facial or body regions, but reliably separating cardiac signals from respiratory and behavioural motion and tracking changes in heart rate across behavioural states remain challenging.

We developed RodeOFlow with the specific purpose of being easily adopted by a wide range of laboratories, using models validated on out-of-distribution datasets representative of commonly used mouse video recording settings, modest computational requirements, and easy-to-use automated workflows. The importance of quantifying behaviour at high resolution for understanding brain function is increasingly evident (18, 59, 60). By turning routinely acquired videos into detailed behavioural measurements, RodeOFlow enables researchers to ask new questions of existing recordings and uncover new relationships between neural activity and behaviour.

## Materials and Methods

### Experimental datasets

Facial pose models were trained on 960 annotated frames from 48 recordings contributed by eight laboratories (23, 61, 62). Body models were trained on 1020 frames from 34 recordings contributed by four laboratories (23, 62). Respiratory validation used simultaneous airflow and video from two datasets: seven recordings at 60 fps and nine recordings at 100 fps. Whiskerpad validation used three 60 fps and six 100 fps recordings. Neural applications used public IBL Brainwide Map data (6). Huntington’s disease analysis used recordings of 10 control and 10 R6/2 mice at early and late stages (46).

### Pose estimation

The facial labeling scheme comprised the nose, mouth, forehead, chin, tear duct, upper and lower eyelids, and six pupil landmarks. The DeepLabCut model used the PyTorch implementation with a ResNet-50 backbone and group normalization (resnet50_gn; output stride 16), heatmap prediction and location refinement. Annotated data were split 95:5 into training and test sets. Training images were cropped to 448 *×*448 pixels using hybrid crop sampling. Augmentation included affine transformations with probability 0.5, rotations of up to *±*30^*°*^, scaling from 0.5 to 1.25, translations of up to 10% of crop size, Gaussian noise and motion blur. Images were normalized for training and inference. AdamW optimization used an initial learning rate of 5 *×* 10^*−*4^. Performance was evaluated using mean average precision.

The 15 body landmarks comprised three points on each near limb, one point on each far paw, three tail points, and the back, ear tip, nose and mouth. The DeepLabCut body model used the same backbone and augmentation settings as the facial model and was trained for 200 epochs with AdamW. The Lightning Pose body model used version `1.8.1` with a `resnet50_animal_ap10k` backbone. Images were resized to 512 *×* 672 pixels, split 95:5 into training and validation sets, and used for 300 training epochs with Adam. Training combined supervised heatmap loss with single-view PCA and temporal-consistency losses.

For generalization assessment, predicted facial landmarks were compared with manual annotations. Euclidean errors were averaged across landmarks within frames and then across frames to obtain recording-level estimates. Held-out in-distribution and IBL out-of-distribution estimates were compared using two-sided Mann–Whitney U tests. A sensitivity analysis subsampled the larger group to the size of the smaller group 1000 times and repeated the comparison.

### Pupil and eye measurements

Pupil keypoints with confidence below 0.99 were excluded. A minimum enclosing circle was fitted to the remaining landmarks using cv2.minEnclosingCircle; its centre and area defined pupil position and size. Missing values were linearly interpolated, and traces were smoothed. Eyelid opening was the Euclidean distance between the upper and lower eyelid landmarks. Blinks were detected from transient decreases in this distance. Detection precision was the proportion of manually inspected detections identified as true blinks and was compared between datasets using a two-sided Mann–Whitney U test. After temporal smoothing, pupil-centroid coordinates were median-filtered over three frames. Frame-to-frame two-dimensional pupil speed was calculated from the Euclidean displacement in the *x* and *y* coordinates and multiplied by the camera frame rate. To account for differences in image scale, speed was divided by a fixed per-recording eye-opening reference, defined as the median of the largest 20% of valid eyelid separations. Saccades were detected using hysteresis on the normalized speed: events began when speed exceeded the recording mean by 1.5 standard deviations and continued until it fell to or below the mean plus 1 standard deviation.

For pupil benchmarking, three experimenters annotated pupil area in Fiji using circular regions. Their frame wise mean provided the reference. Inter-rater error was estimated by leaving out one annotator and comparing that annotation with the remaining annotators. Video estimates were evaluated using root-mean-square error (RMSE), normalized to this human annotation error. Each experimenter also ran Facemap for each recording, and results were averaged across runs. Jitter was the standard deviation of the residual pupil-area trace after subtracting a 31 frame rolling median. Paired methods were compared within recordings.

### Dense optical flow and regional projection

Dense optical flow was computed between consecutive greyscale frames. RodeOFlow provides GPU Farnebäck and CPU Dense Inverse Search (DIS) implementations in OpenCV. Farnebäck settings were five pyramid levels, pyramid scale 0.5, window size 25 pixels, three iterations, `polyN` = 5 and `polySigma` = 1.2. GPU computation and host–device transfers used separate asynchronous CUDA streams. DIS used the medium preset and vectorized regional operations. For a region *R* containing *N*_*r*_ *pixels*, horizontal and vertical displacement components were averaged separately to obtain the regional vector. Its magnitude was the Euclidean norm of the mean vector, and its direction was calculated with `atan2`. This magnitude measures coherent regional displacement, rather than the mean magnitude of all pixel vectors.

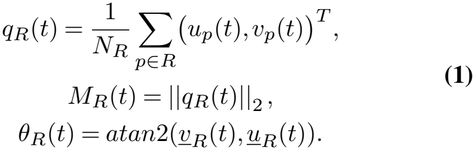

PCA was fitted to the centred, framewise regional vectors. The projection onto the first loading vector produced the signed motion trace. Thus, PCA was applied to an array with frames as observations and horizontal and vertical displacement as its two features. Projection signs were oriented consistently before assigning physiological labels.

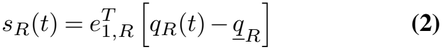

### Facial segmentation

Time-averaged facial keypoints (landmarks) defined geometric masks for the nose, whisker-pad, mouth and cheek. Region position and size were scaled to the relative landmark positions. To refine these masks, 300 pairs of consecutive frames were sampled across each recording. Optical flow was calculated, restricted to the geometric face area and spatially downsampled twofold. Absolute horizontal and vertical components formed a non-negative calibration matrix. Vectors with magnitude below 0.25 pixels were suppressed, and magnitudes above the 99th percentile were clipped.

The matrix was decomposed into 12 NMF components using multiplicative updates. Gaussian-smoothed circular priors centred on anatomical anchors initialized the spatial components. Optimization used at most 400 iterations, tolerance 10^*−*3^, and sparse spatial regularization with *α*_*H*_ = 0.6 and l1_ratio = 1. Spatial components were upsampled and assigned one-to-one to anatomical anchors by overlap with Gaussian probes. Components with overlap below 0.005 were unassigned. Accepted footprints were constrained locally, normalized and thresholded at 0.3; the connected component containing the anchor was retained. If no suitable component was identified, the original geometric mask was used.

### Validation against nasal airflow

Airflow data was sampled at 10 kHz using a Honeywell AWM3300V sensor and synchronized to video. Missing values were linearly interpolated before filtering. Airflow recorded synchronously to 60 fps camera recordings was low-pass filtered at 25 Hz and resampled to 60 Hz; airflow recorded synchronously to 100 fps camera recordings was low-pass filtered at 40 Hz and resampled to 100 Hz. The regional nose projection was z-scored within recording. For the keypoint comparison, displacement vectors from three Facemap nose points were used to determine a shared principal axis, projected onto that axis, z-scored and averaged. Motion-energy features were obtained from the Facemap motion-SVD output.

Power spectra were estimated using Hann windows and normalized within each recording. Respiratory frequency was the maximum-power frequency between 2 and 15 Hz in 3 *s* windows. Windows were classified from airflow as breathing (*<* 6 Hz) or sniffing (*≥* 6 Hz); video-derived frequencies were measured in those same windows. Thus, the respiratory state was defined independently of the video signal.

For event alignment, slow airflow drift was removed with a centred rolling median and the signal was z-scored. Rising zero crossings defined airflow inhalation onset. Nose motion was aligned to these events, and its change across the specified pre- and post-onset intervals was compared with circularly shifted controls. Peak-aligned averages and cycle-level absolute timing errors characterized correspondence to airflow inhalation peaks. The 60 Hz video sampling interval was 16.7 ms; interpolated curves were used for visualization and peak estimation without implying a higher acquisition rate.

Phase locking between airflow and video-derived signals was quantified using the phase-locking value (PLV). Instantaneous phases were obtained by applying the Hilbert transform to the band-pass-filtered signals. PLV was calculated as the magnitude of the mean of the complex unit vectors representing the phase differences across all valid samples. The group-level null distribution was generated using 10,000 phase-randomized surrogates.

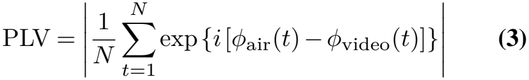

For respiratory-half-cycle classification, resampled airflow was segmented at alternating zero crossings. Half-cycles shorter than three frames or longer than 0.5 *s* were excluded. The mean video feature within each half-cycle was used to classify inhalation versus exhalation with logistic regression, standardized inputs and balanced class weighting. Consecutive half-cycles were grouped into 6 *s* blocks; blocks were randomly assigned to training (80%) or test (20%) sets. Performance was evaluated on held-out half-cycles using balanced accuracy and area under the receiver-operating-characteristic curve. This analysis assessed signal information within airflow-defined intervals.

### Validation against manual whiskerpad tracking

An identifiable follicle was tracked frame by frame in Fiji to obtain horizontal and vertical coordinates. Manual annotations covered a 2 *s* segment per recording: 120 *frames* at 60 Hz or 200 *frames* at 100 Hz. Coordinate differences provided manual displacement vectors. Regional whiskerpad vectors were averaged and projected onto their dominant PCA axis as described for nose motion. Comparable signals were derived from Facemap keypoints and motion energy. Agreement was quantified by Pearson correlation and PLV, with paired recording-level comparisons. The displayed PLV analysis used a 10 *−* 30 Hz band.

### Coordination between respiration and whiskerpad motion

For the matched Fig. 4 analysis, nose motion was filtered at 4 *−* 10 Hz and whiskerpad motion at 4 *−* 12 Hz, 14 *−* 22 Hz or 4 *−* 25 Hz. Fourth-order Butterworth filters were applied forward and backward within continuous valid segments, followed by a Hilbert transform. One second at each segment edge was discarded. Analyses used complete 4 *s* blocks with valid signals in all compared bands. Blocks were excluded when the median analytic amplitude of the nose or any whiskerpad band fell below 25% of its recording-wide median. A recording required at least three accepted blocks and ten events for the relevant event comparison. Slow-whiskerpad positive and negative peaks defined the protraction and retraction events in Fig. 4k,l. The reciprocal analysis sampled whiskerpad phase at rising zero crossings, positive peaks, falling zero crossings and negative peaks of the nose signal (Fig. S8c). Physiological labels were assigned using the validated sign convention. Event-phase concentration was quantified with PPC (63):

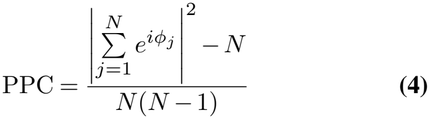

Events were pooled across accepted blocks within recordings before calculating *PPC*. Circular densities were estimated within recordings using a von Mises kernel with concentration *κ* = 8 and then averaged across recordings. Plotted densities integrate to one around the cycle and have units of 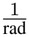; a uniform density is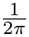. *PPC* is dimensionless.

For continuous whiskerpad:nose relationships, the generalized phase differences were *ϕ*_*w*_ *− ϕ*_*r*_ for 1:1, *ϕ*_*w*_ *−* 2*ϕ*_*r*_ for 2:1 and 2*ϕ*_*w*_ *− ϕ*_*r*_ for 1:2. PLV was calculated by pooling valid complex phase-difference vectors across accepted blocks within each recording. It was therefore calculated from all retained samples, rather than by averaging window-level PLVs.

Null distributions used 999 circular shifts within the accepted 4 *s* blocks, with shifts at least 0.5 *s* from either end and the same shift schedule across compared bands.

Recording-level estimates were averaged for each surrogate draw. One-sided Monte Carlo P values included the observed configuration, (1+ number of null values at least as large as observed)/(999+1). Planned recording-level paired contrasts used exact sign-flip tests; Holm correction was applied within defined comparison families.

### Neural activity associated with facial rhythms

IBL spike times were aligned to video timestamps, and units were assigned to regions using the dataset’s anatomical annotations. For the nose analysis, the projection was filtered at 2 *−* 15 Hz and Hilbert phase was extracted. Analyses used all trials, units with mean firing rate above 0.5 Hz, and frames above the fourth percentile of optical flow magnitude. Spikes were assigned to 18 phase bins, and firing rates were calculated by dividing spike counts by the time spent in each bin. Even-trial tuning curves were circularly smoothed with a Gaussian kernel (*σ* = 1.5 bins), z-scored and used to order units by preferred phase. That ordering was then applied to independently calculated odd-trial tuning curves. For each session to assess tuning consistency, preferred phases of significantly tuned units were combined into a circular mean vector weighted by unit *PLV* . Across-session phase concentration was assessed using a Rayleigh test.

For the whiskerpad analysis, motion was projected onto its principal axis and a cycle position was assigned to each valid frame. Movement frames above the tenth percentile of optical flow magnitude were retained. Firing rates were corrected for occupancy in 18 bins, and units contributing fewer than 50 spikes were excluded. Preferred cycle timing and modulation concentration were quantified as the angle and resultant vector length of the circular mean, weighted by occupancy-corrected firing rates. This occupancy-corrected statistic is distinct from a direct spike-phase *PLV* . Unit-level statistical significance was assessed against null controls generated by circularly time-shifting spike trains by at least 2 s.

### Paw tracking and stride segmentation

Treadmill velocity was recorded using an optical sensor (Luigs & Neumann, Ratingen, Germany) pointed at the main cylinder and calculated as described before (23) before tracked paw coordinates (from RodeOFlow’s LP body model) were aligned with it. Coordinates were masked when tracking likelihood fell below 0.9 for near forepaws and near hindpaws, 0.5 for far forepaw and 0.7 for far hindpaw. For the remaining body landmarks, threshold were 0.9 for the ear tip, nose and mouth, and 0.5 for the back and three tail keypoints. Trajectories were smoothed using a seven-frame Hann window, with remaining missing samples kept masked. Treadmill velocity was calculated from position changes. Locomotion onset required a sustained increase above a robust baseline threshold after a quiescent interval. Paw onset was the first increase above two baseline standard deviations sustained for at least 80% of an 80 *− ms* interval. Paw–treadmill latency was summarized by the recording median. One-sided Wilcoxon signed-rank tests compared these latencies with zero, with Holm correction across four paws.

For gait measurements, the near hindpaw trajectory was expressed relative to the body at 75 Hz. Gaps of up to 100 ms were interpolated, and traces were smoothed with a short Hann window. Successive posterior troughs defined inferred liftoff, and the intervening anterior maximum defined inferred touchdown. Swing and stance durations were the trough-to-peak and peak-to-next-trough intervals. Stride frequency was the reciprocal of the complete stride duration; swing fraction was swing duration divided by stride duration. Candidate troughs required at least 8 pixel prominence and 0.12 *s* separation. Retained strides lasted 0.12 *−* 1.50 *s*, had at least 90% valid hindpaw samples and at least 15 pixel excursion, and contained a valid intervening maximum without an additional prominent trough. Speed-conditioned analyses required at least 90% speed coverage. The reported locomotor selection used median speed *≥* 2 cm/s and at least half the samples above 2.5 cm/s. Strides were grouped by median speed into 0 *−* 2.5 cm/s, 2.5 *−* 5 cm/s, 5 *−* 10 cm/s, 10 *−* 25 cm/s and *>* 25 cm/s bins.

A recording contributed to a gait bin when at least 20 strides were available. Limb flexion was 180^*°*^ minus the internal angle formed by the three limb landmarks. Recording medians were compared across the four locomotor bins using Friedman tests, followed by planned adjacent-bin Wilcoxon signed-rank tests with Holm correction within each measure.

Eight recordings contributed to all four bins. Interlimb coordination was summarized from correlations between horizontal paw trajectories for diagonal, homologous and ipsilateral pairs.

### Huntington’s disease model analysis

Videos of spontaneous wheel running were analyzed for 10 control and 10 R6/2 mice at early and late stages (46). Recordings from both control and R6/2 mice were acquired at 30 or 60 frames/s. Tracking data from 60 frames/s recordings were downsampled by retaining every second frame, yielding a common analysis rate of 30 frames/s. The pretrained body model was applied without dataset-specific relabeling. Hindpaw clearance, timing, range of motion, strides per minute and the fraction of time spent stepping were calculated from the tracked trajectories.

Animal-level summaries were compared between stages using paired two-sided Wilcoxon tests and between genotypes using Mann–Whitney U tests, with Holm correction for the stated comparison families. Longitudinal effects were also evaluated using mixed ANOVA with stage as a within-animal factor and genotype as a between-animal factor, with log(1 + *x*) transformation of stride rates. Individual-stride distributions were displayed separately and compared using Mann–Whitney U tests.

### Facial timing relative to stride events

Nose, whiskerpad and hindpaw trajectories were aligned to inferred hindpaw liftoff and touchdown. For the facial-timing analysis, accepted strides lasted 0.10 *−* 0.40 *s*, had at least 90% valid hindpaw tracking and contained an intervening touchdown. Respiratory phase from the 6 *−* 10 Hz nose signal and whiskerpad phase from the 4 *−* 12 Hz signal were sampled at each paw event. Strides were assigned by median speed to 2 *−* 5 cm/s, 5 *−* 10 cm/s, 10 *−* 25 cm/s and *≥* 25 cm/s bins. Circular densities and *PPC* were calculated within recordings and summarized across a matched cohort. The supplementary band analysis repeated this procedure at the same paw events for 4 *−* 12 Hz, 14 *−* 22 Hz and 4 *−* 25 Hz.

In the reciprocal analysis, we determined where in the hindpaw stride cycle each respiratory or whiskerpad event occurred (Fig. S10c)

### Prediction of slow whiskerpad motion

The target was the 4 *−* 12 Hz whiskerpad projection. Ridge regression with an intercept and penalty *α* = 1 compared five predictor sets: velocity *V, V* + stride timing *S, V* + respiratory timing *R, V* + *R* + *S*, and *V* + *R* + *S* with speed-dependent timing coefficients. Respiratory and stride predictors were sine and cosine functions of their respective phases. Stride phase advanced linearly from 0 to 2*π* between consecutive accepted liftoffs.

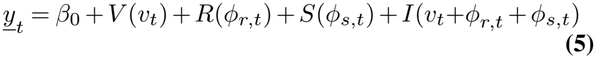

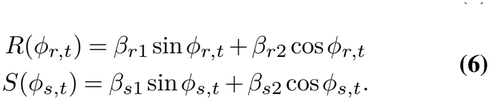

In the pooled models, *V* included speed, squared speed and indicators for the three upper speed bins, with 2 *−* 5 cm/s as reference. The interaction model multiplied these bin indicators by each respiratory and stride sine/cosine term, allowing their coefficients to differ by speed. It did not include a respiratory-by-stride phase interaction. Only samples with all required variables and speed *≥* 2 cm/s were retained. Recordings required at least 500 valid samples and coverage of at least two speed bins.

Each recording’s original timeline was divided into five contiguous folds. In each fold, the held-out block was excluded from training, together with a 2 *s* buffer on either side. Predictors were standardized using training samples only. Model coefficients and scaling parameters were then applied unchanged to the held-out predictors. Folds required at least 100 training and 20 test samples, and recordings required at least three usable folds. Model performance was *R*^2^ calculated across the pooled held-out predictions, using identical samples and folds for every model compared. Thus, the analysis evaluated prediction of simultaneously measured whiskerpad motion in unseen time blocks, not forecasting of future motion.

Within each speed bin, separate models included speed and squared speed with respiratory timing, stride timing or both. At least 200 valid samples were required per bin. The added respiratory contribution was *R*^2^ (*V* + *R* + *S*) *− R*^2^ (*V* + *S*); the added stride contribution was *R*^2^ (*V* + *R* + *S − R*^2^ (*V* + *R*). Comparisons used recordings with complete data across the required bins. Planned positive model gains were tested using exact paired one-sided sign-flip tests, with Holm correction within the specified families. Speed dependence was assessed using Friedman tests.

### Reduced-model control for prediction gains

For each nested comparison, the reduced model was fitted to the observed response to obtain fitted values *µ* and residuals *e* = *y− mu*. This fit was used only to generate surrogate responses, not to calculate reported cross-validation scores. Each surrogate independently multiplied residuals within 10 *s* blocks of the original recording timeline by +1 or *−*1, with a randomized block origin, and added them back to the reduced-model fit:

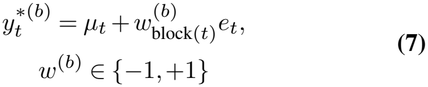

Predictors and cross-validation folds were held fixed. Both models were refitted using the surrogate training responses and evaluated against the surrogate held-out responses. Their difference in held-out *R*^2^ formed one surrogate gain. This procedure was repeated 999 times. For each draw, gains were averaged over the same recordings as the observed comparison. One-sided P values used the plus-one correction and were Holm-adjusted across the prespecified control family. The control retained predictor covariance and the reduced-model relationship while perturbing residual alignment in blocks; it is a restricted block wild bootstrap, not a shuffle of all predictors.

### Statistical reporting

Analyses were summarized at the recording or animal-level as specified above. Paired comparisons used matched observations. Exact sign-flip tests enumerated sign assignments for the recording-level differences. Monte Carlo null tests included the observed configuration in the numerator and denominator. Multiple comparisons were corrected within explicitly defined families.

## ACKNOWLEDGEMENTS

The authors would like to thank Yangfan Peng (Charité Berlin), Graziana Gatto (Cologne University Hospital), and Michaël Elbaz (Northwestern University) for their insightful comments and discussions while preparing this manuscript. The authors would also like to thank Yangfan Peng, Martin Fuhrmann (DZNE Bonn), Andrea Burgalossi (University of Tübingen) for sharing video data with us to train DLC/LP keypoint models. The authors received funding from the European Union (ERC, “TempCOdE”, 101077017, to T.A.; ERC, “LearnMamBo”, 101220791, to O.B.) and the German Research Foundation (#466488864 “FOR5424 MODOLFOR” to T.A.; #573564419 “CRC1690”, #390729940, “MBExC” EXC 2067, to O.B.; #431549029-A09 “CRC1451” to I.D.; #553505785 “CRC1436” to O.B. and S.R.; #362321501 “RTG2413 SynAGE” to S.R.).

## AUTHOR CONTRIBUTIONS

O.B., L.Q.B. and J.F. conceptualized the study. L.Q.B., J.F. and O.B. developed the methodology. A.S., S.B., R.P.M., J.M.P.P. and O.B. acquired the raw data. L.Q.B., J.F. and O.B. developed the software. L.Q.B. and J.F. conducted the formal analysis, validated and curated the data. L.Q.B., J.F. and O.B. constructed visualizations. O.B. supervised the project. J.G., J.M.P.P., S.M., E.M., J.G., I.D. and T.A. supervised data acquisition. O.B., S.R., J.M.P.P., S.M., E.M., J.G., I.D. and T.A. acquired funding. O.B., L.Q.B. and J.F. wrote the manuscript with input from J.M.P.P., I.D., J.G., R.P.M., A.S., T.A. and S.B.

## CODE AND DATA AVAILABILITY

RodeOFlow software and example datasets are available at https://github.com/BarnstedtLab/RodeOFlow. Raw data used for analyses in the paper will be made available upon final publication.

---

**Figure S1.**
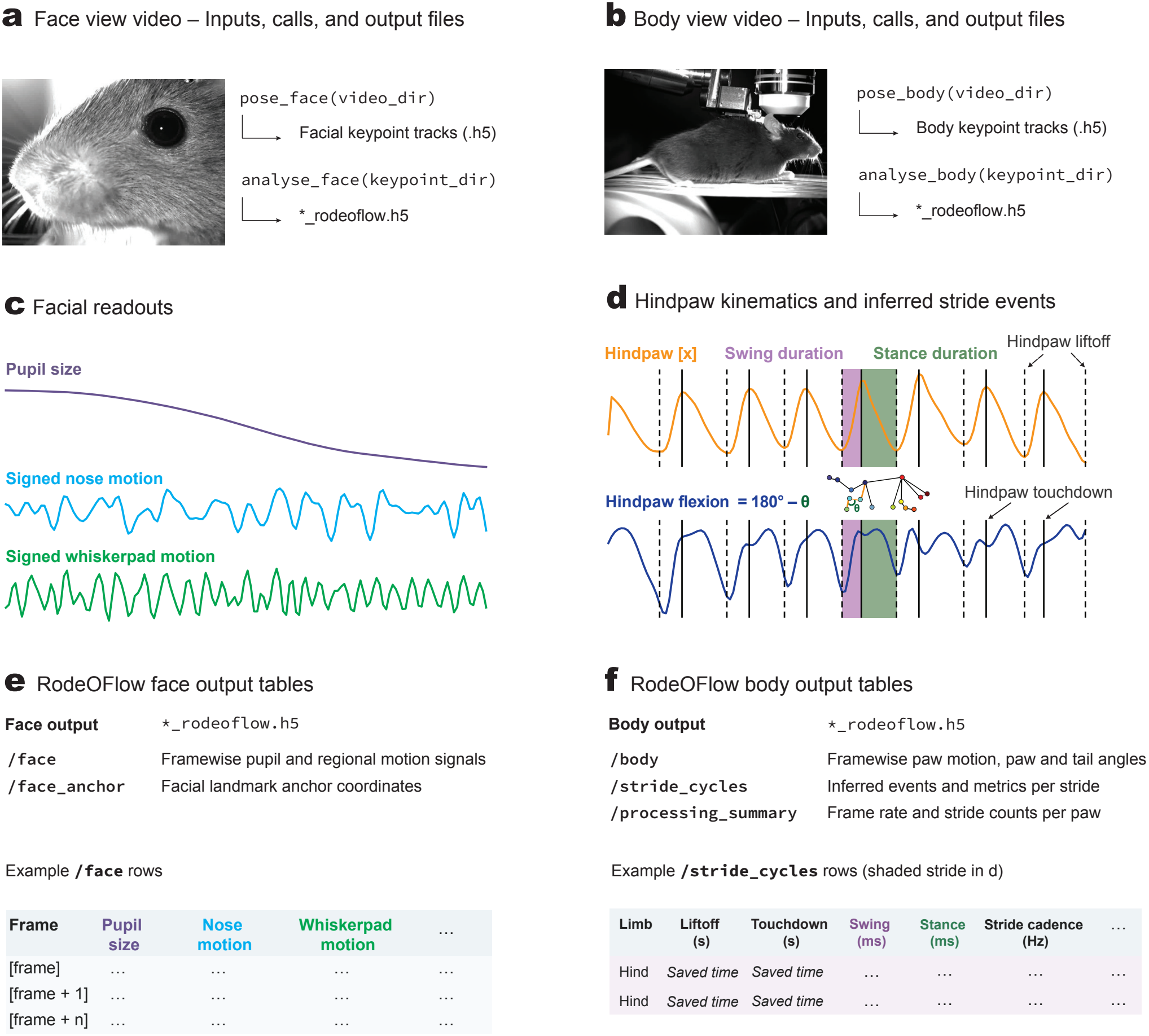
RodeOFlow processing workflows, behavioural readouts and output structure. **a**,**b**, Face view (**a**) and body view (**b**) processing workflow. `pose_face` and `pose_body` generate keypoint tracks; `analyse_face` and `analyse_body` extract behavioural readouts and save them in `*_rodeoflow.h5` files. **c**, Example facial readouts: pupil size and signed nose and whiskerpad motion. **d**, Example hindpaw displacement and flexion traces with inferred liftoff and touchdown events. Purple and green shading indicate swing and stance, respectively. Hindpaw flexion is defined as 180*°* minus the internal joint angle (*θ*). **e**,**f**, Face (**e**) and body (**f**) output structure, with illustrative rows from framewise /face and per stride `stride_cycles` tables. Selected columns are shown. Stride cadence is the reciprocal of stride duration.

**Figure S2.**
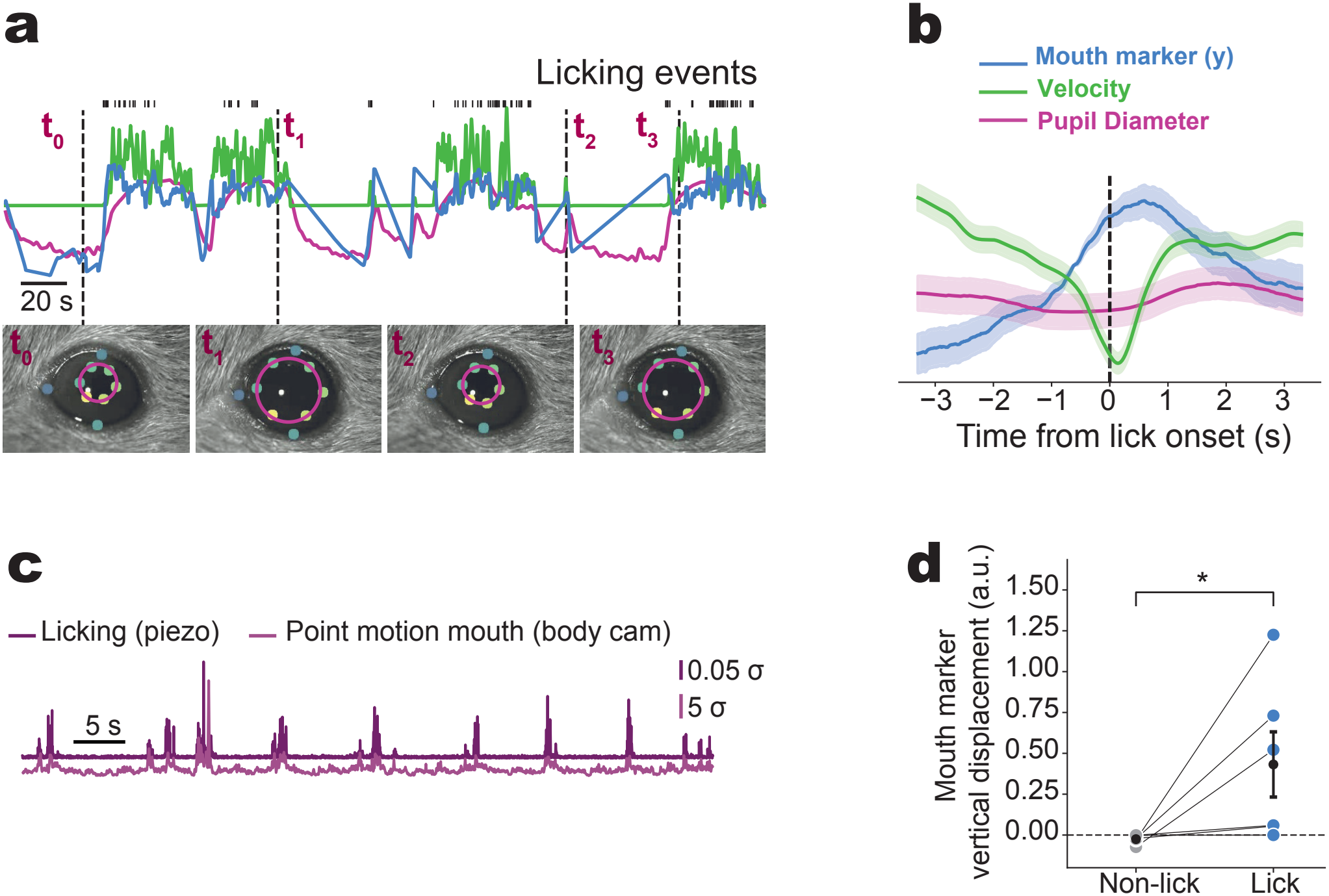
Additional examples and validation of pupil and mouth movement readouts. **a**, Example recording showing vertical mouth marker displacement (blue), treadmill velocity (green), and pupil diameter (magenta). Black ticks indicate piezo detected licking events. Dashed lines mark the times of the eye images below, shown with tracked and fitted pupil outlines. **b**, Mouth marker displacement, velocity, and pupil diameter aligned to detected licking events in the example recording. Lines and shading show mean and s.e.m. across events; the dashed line marks event time. **c**, Example piezo signal and mouth marker motion from the body view camera. **d**, Mean vertical mouth marker displacement during licking and non-licking periods (*n* = 6 recordings). Points represent recordings. Black points and error bars show mean and s.e.m. Licking periods comprised approximately 0.33 fl*s* windows centred on detected events. Displacement was z-scored within each recording and oriented so that licking associated displacement was positive. Paired two-sided Wilcoxon signed-ranked test, *P* = 0.03.

**Figure S3.**
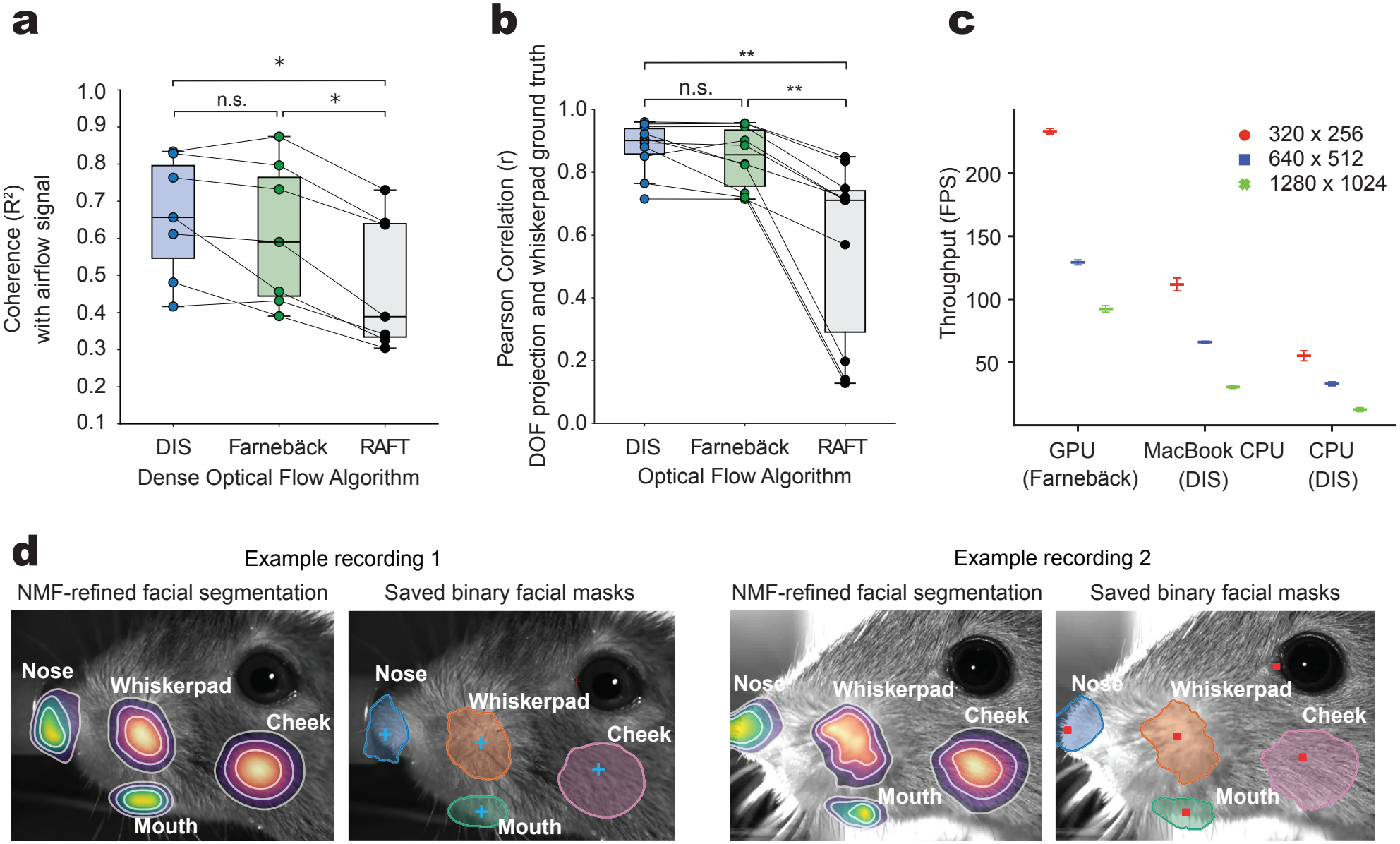
Dense optical flow benchmarking and facial segmentation. **a**, Coherence between dense optical flow derived nose motion and simultaneously recorded airflow from the validation dataset in Fig. 3, compared across DIS, Farnebäck, and RAFT DOF algorithms. **b**, Pearson correlation between projected whiskerpad motion and manually labelled ground truth data from Fig. 4 for the same three algorithms. **c**, Processing throughput at three image resolutions for GPU-based Farnebäck and CPU-based Dense Inverse Search (DIS) implementations on the indicated platforms. Horizontal bars indicate mean runtimes, vertical error bars denote *±*1SD (*n* = 100 runs). See also Tables S1 and S2 for full specifications. **d**, NMF-refined facial segmentations (left) and corresponding saved binary masks (right) for the nose, whiskerpad, mouth, and cheek in two example recordings. **a**,**b**, Points represent recordings; lines connect measurements from the same recording. Boxes show medians and interquartile ranges. Statistical comparisons are indicated above the plots (\**P <* 0.05, \*\**P <* 0.01; n.s., not significant).

**Figure S4.**
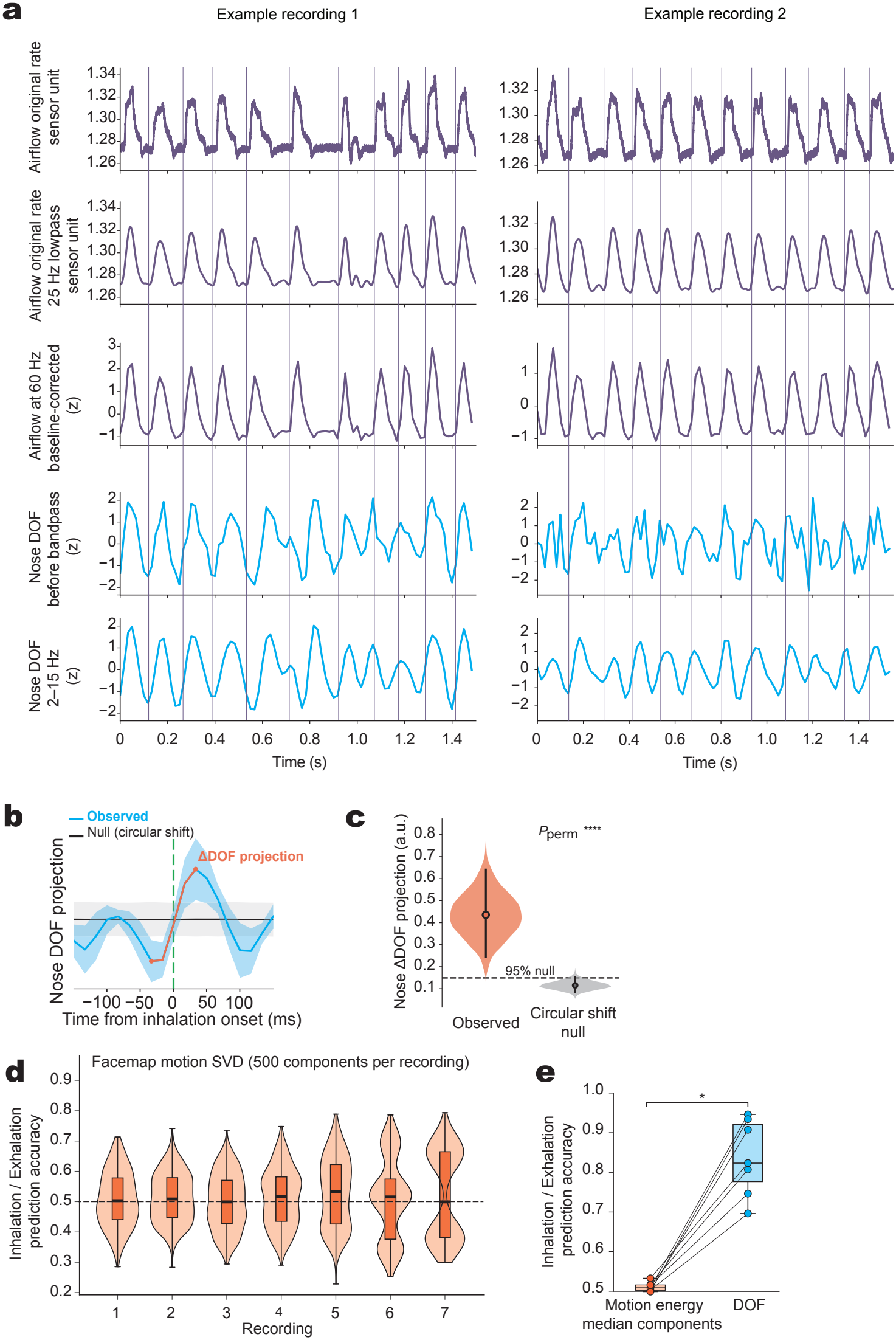
Processing and respiratory validation of nose motion signals. **a**, Example traces from two recordings in Fig. 3 showing from top to bottom: acquired airflow; airflow after 25 Hz lowpass filtering; airflow resampled to 60 Hz, baseline corrected and z-scored; and z-scored nose DOF projection before bandpass filtering and after filtering at 2 *−* 15 Hz. **b**, Nose DOF projection aligned to airflow-defined inhalation onset (green dashed line). Blue line and shading show mean *±* s.e.m. across seven recordings; black line and grey shading show the circular shift null mean and pointwise 95% interval. Orange highlights the trough-to-peak excursion (ΔDOF). **c**, Observed mean ΔDOF compared with a null distribution generated from 10,000 circular shifts. Violins show the bootstrap distribution of the observed mean and the circular-shift null distribution; points and bars indicate means and 95% intervals. The dashed line marks the 95th percentile of the null distribution. One-sided permutation test, *P* = 0.0001. **d**, Inhalation/exhalation prediction accuracies obtained from 500 individual FaceMap motion energy SVD components per recording. Violins show component level distributions; embedded boxes show medians and interquartile ranges. The dashed line indicates chance accuracy (0.5). **e**, Recording-level comparison of nose DOF accuracy with the median accuracy across the 500 motion energy components (*n* = 7 recordings). Points represent recordings; lines connect paired measurements. Boxes show medians and interquartile ranges. Paired two-sided Wilcoxon signed-rank test; *P* = 0.0156.

**Figure S5.**
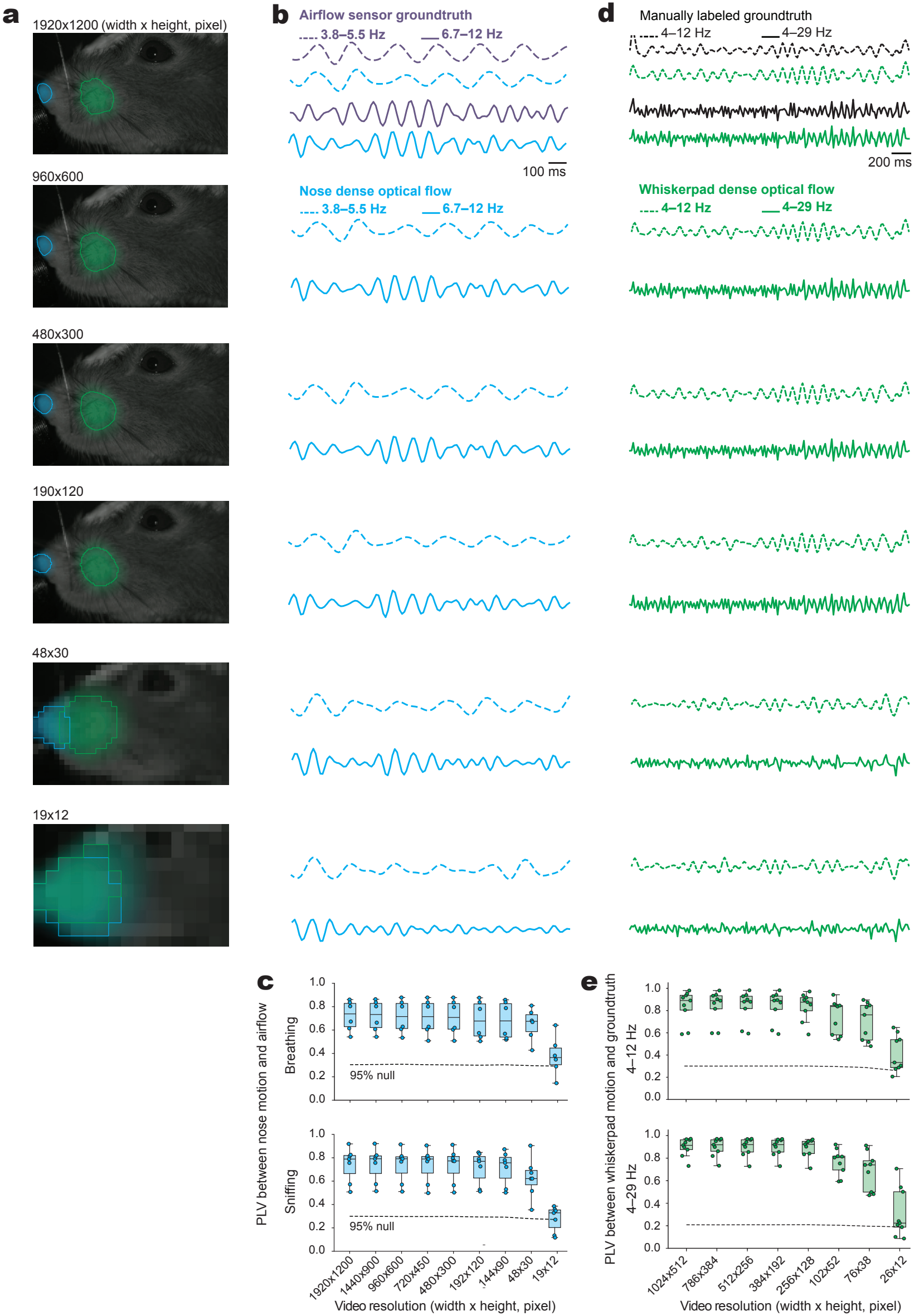
Performance of RodeOFlow respiratory and whisking estimates across image resolutions. **a**, Representative video frames at decreasing spatial resolutions, with nose (blue) and whiskerpad (green) regions overlaid. Image dimensions are indicated as width x height in pixels. **b**, Representative airflow signals (purple) and RodeOFlow’s nose DOF traces across image resolutions, shown for slow nose movement (breathing: 3.8 *−* 5.5 Hz, dashed) and fast nose movement (sniffing 6.7 *−* 12 Hz, solid). **c**, Phase-locking value between RodeOFlow’s nose DOF and airflow during breathing (top) and sniffing (bottom) across image resolutions. **d**, Representative manually tracked whisker follicle displacement (black) and video-derived whiskerpad DOF traces in the 4 *−* 12 Hz(dashed) and 4 *−* 29 Hz (solid) bands. **e**, PLV between RodeOFlow’s whiskerpad DOF and manually tracked follicle displacement in the 4 *−* 12 Hz (top) and 4 *−* 29 Hz (bottom) bands across image resolutions. Boxplots show the median and interquartile range, with individual recordings overlaid. Dashed horizontal lines in **c**,**e** indicate the 95th percentile group level PLV null distributions obtained from circular time shifted surrogates (nose DOF, 500 surrogates) or Fourier phase randomized surrogates (whiskerpad DOF, 2000 surrogates).

**Figure S6.**
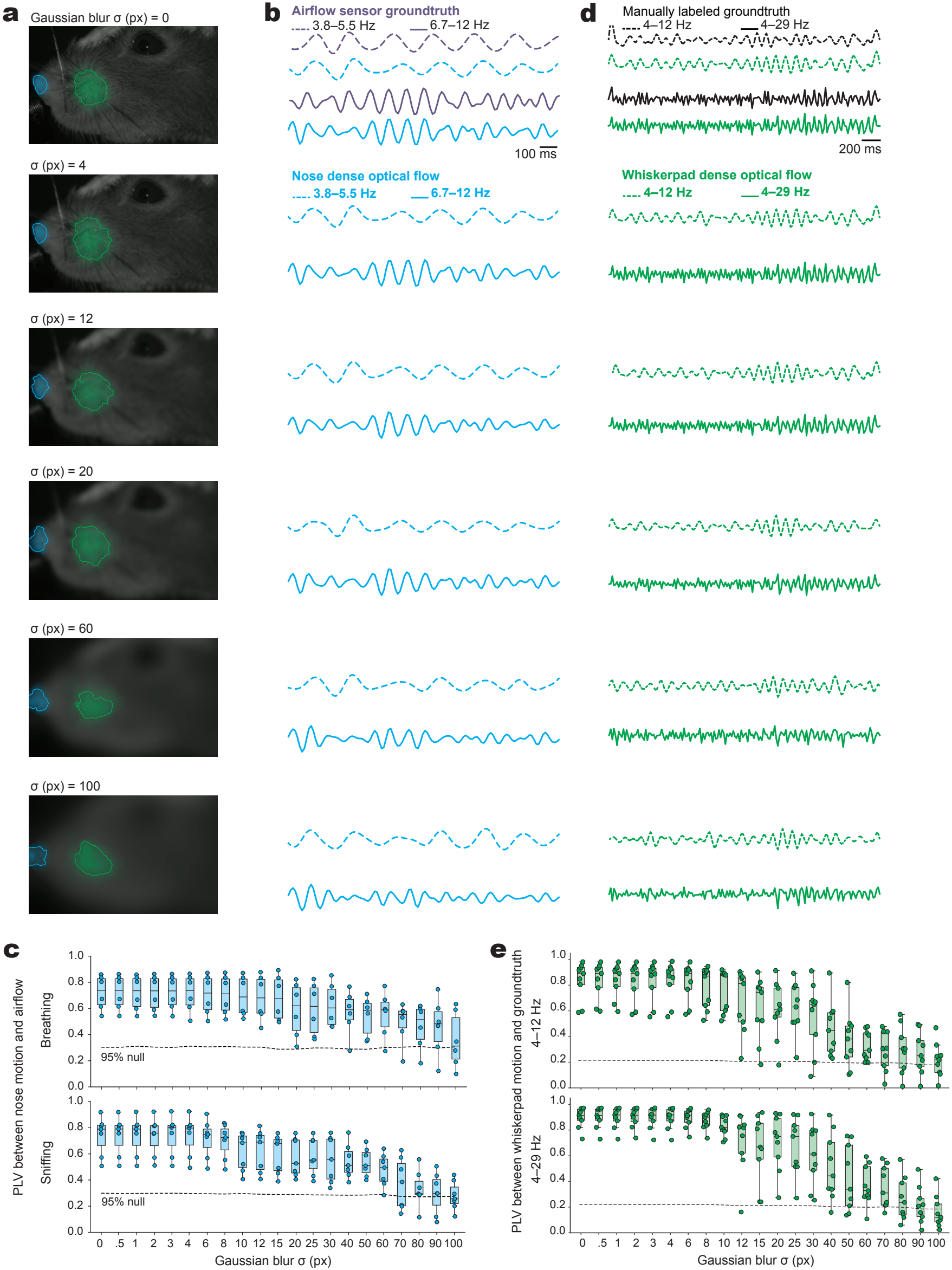
Sensitivity of RodeOFlow respiratory and whisking proxies to image blur. **a**, Representative video frames following Gaussian blurring with increasing standard deviation (*σ*, pixels), with nasal (cyan) and whiskerpad (green) regions overlaid. **b**, Representative airflow signals (purple) and RodeOFlow’s nose DOF traces (cyan) across blur conditions, shown for breathing (3.8 *−* 5.5 Hz, dashed) and sniffing (6.7 *−* 12 Hz, solid). **c**, PLV between nose DOF and airflow during breathing (top) and sniffing (bottom) as a function of Gaussian blur. **d**, Representative manually tracked whisker follicle displacement (black) and RodeOFlow’s whiskerpad DOF traces (green) in the 4 *−* 12 Hz (dashed) and 4 *−* 29 Hz (solid) bands across blur conditions. **e**, PLV between whisker-pad DOF and manually tracked follicle displacement in the 4 *−* 12 Hz (top) and 4 *−* 29 Hz (bottom) bands. Boxplots show the median and IQR, with individual recordings overlaid. Dashed horizontal lines in c,e indicate the 95th percentile group level PLV null distributions obtained from circular time shifted surrogates (nose DOF, 500 surrogates) or Fourier phase randomized surrogates (whiskerpad DOF, 2000 surrogates).

**Figure S7.**
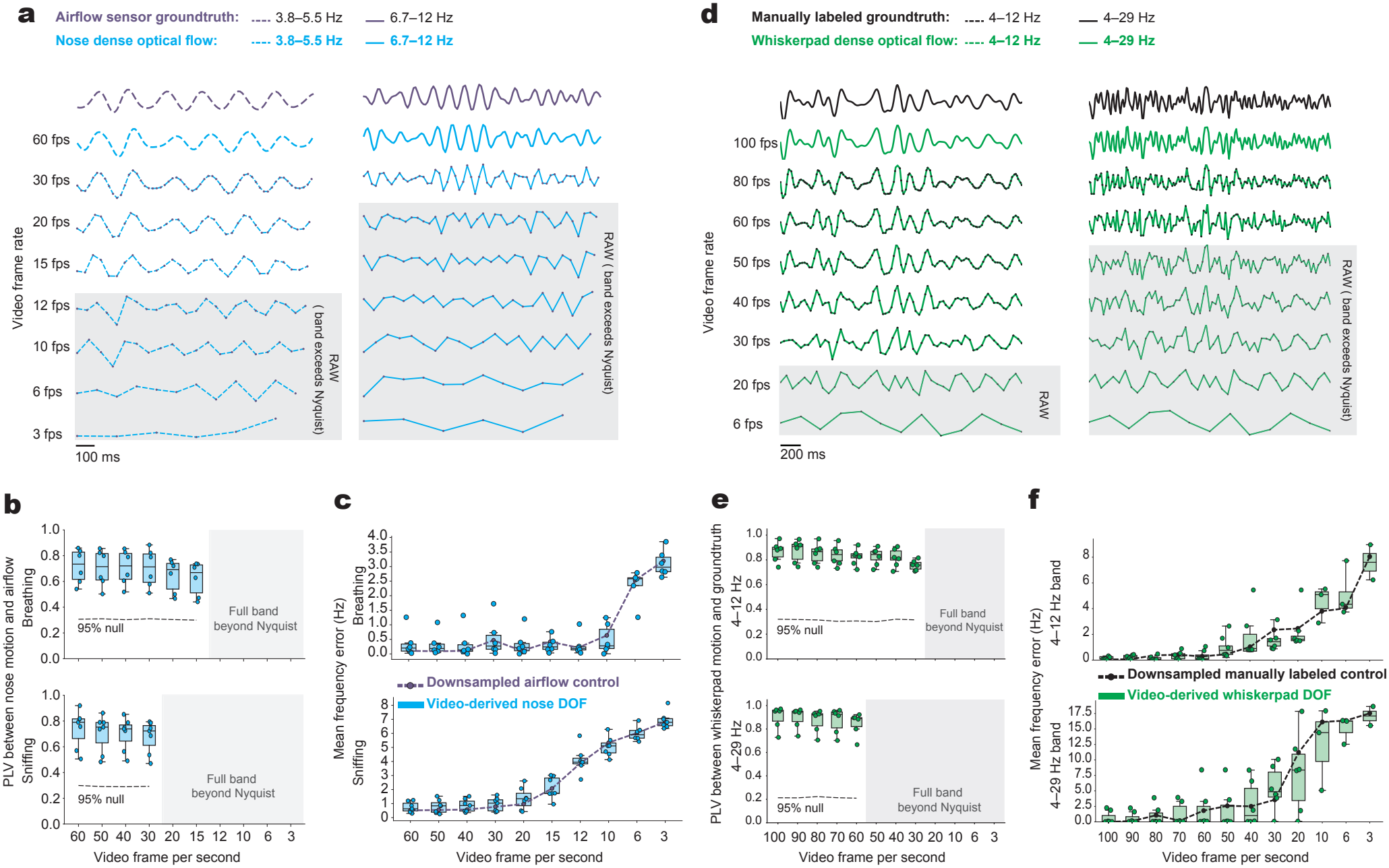
Temporal sampling limits of RodeOFlow respiratory and whisking estimates. **a**, Representative airflow signals (purple) and RodeOFlow’s nose DOF traces (cyan) during breathing (3.8 *−* 5.5 Hz, dashed) and sniffing (6.7 *−* 12 Hz, solid) following systematic reductions in video frame rate from 60 fps. **b**, PLV between nose DOF and airflow during breathing (top) and sniffing (bottom) across frame rates. **c**, Mean absolute dominant frequency error between RodeOFlow’s nose motion and airflow during breathing (top) and sniffing (bottom). Purple dotted lines indicate sampling only controls obtained by downsampling the airflow reference to the corresponding frame rates. **d**, Representative manually tracked whisker follicle displacement (black) and RodeOFlow’s whiskerpad DOF traces (green) in the 4 *−* 12 Hz (dashed) and 4 *−* 29 Hz (solid) bands following reductions in video frame rate from 100 fps. **e**, PLV between whiskerpad DOF and manually tracked follicle displacement in the 4 *−* 12 Hz (top) and 4 *−* 29 Hz (bottom) bands across frame rates. **f**, Mean absolute dominant frequency error between RodeOFlow’s whiskerpad motion and manual follicle tracking in the 4 *−* 12 Hz (top) and 4 *−* 29 Hz (bottom) bands. Black dashed lines indicate sampling only controls obtained by downsampling the manually tracked motion signal. Boxplots show the median and IQR, with individual recordings overlaid. Dashed lines in b,e indicate the 95th percentile of group level PLV null distributions obtained from circular time shifted surrogates (nose DOF, 500 surrogates) or Fourier phase randomized surrogates (whiskerpad DOF, 1,000 surrogates). Gray shading indicates conditions where the full analysis band reaches or exceeds the Nyquist frequency; unfiltered traces are shown in a,d, and full-band PLV was not evaluated in b,e.

**Figure S8.**
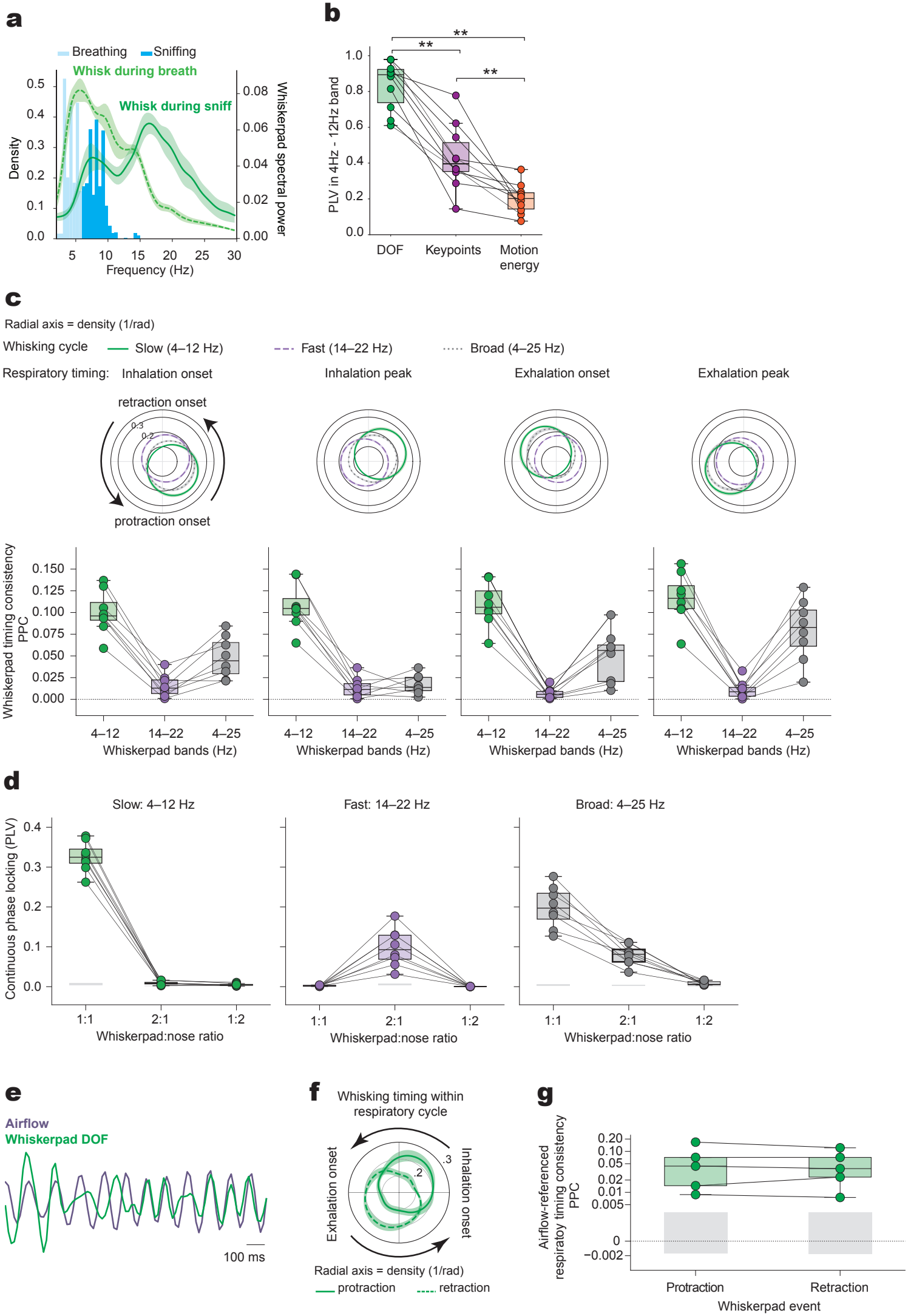
Frequency-dependent coordination of whiskerpad movements and respiration. **a**, Airflow-derived respiratory frequency distributions during breathing and sniffing, overlaid with normalized whiskerpad power spectra for each state. Spectral lines and shading show mean *±* s.e.m. across recordings. **b**, Airflow phase locking of nasal-motion estimates obtained using DOF, keypoints or motion energy in the 4 *−* 12 Hz band, complementing the comparison in main Fig. 4. Paired two-sided Wilcoxon signed-rank tests; \*\**P*_Holm_ *<* 0.01. **c**, Whiskerpad phase distributions at nasal-motion-defined inhalation onset, inhalation peak, exhalation onset and exhalation peak, calculated for slow (4 *−* 12 Hz), fast (14 *−* 22 Hz) and broad-band (4 *−* 25 Hz) motion. Curves and shading show mean *±* s.e.m. across eight recordings; radial axes indicate probability density. Below, corresponding recording level PPC. **d**, Continuous phase locking values (PLV) between whiskerpad and nasal motion at whiskerpad:nose frequency ratios of 1:1, 2:1 and 1:2, calculated separately for each whiskerpad band (*n* = 8 recordings). **e**, Example simultaneously recorded airflow and whiskerpad DOF traces from the airflow validation dataset. **f**, Airflow-referenced respiratory phase distributions at whiskerpad protraction and retraction onset. Lines and shading show mean *±* s.e.m. across five recordings. **g**, Corresponding airflow-referenced PPC. Grey regions indicate the central 95% interval of the mouse-weighted group mean circular shift null. The vertical axis is linear within *±*0.005 and logarithmic outside this range. **b**,**c**,**d**,**g**, Points represent recordings; lines connect paired measurements. Boxes show medians and interquartile ranges; whiskers extend to the most extreme observations within 1.5 times the interquartile range.

**Figure S9.**
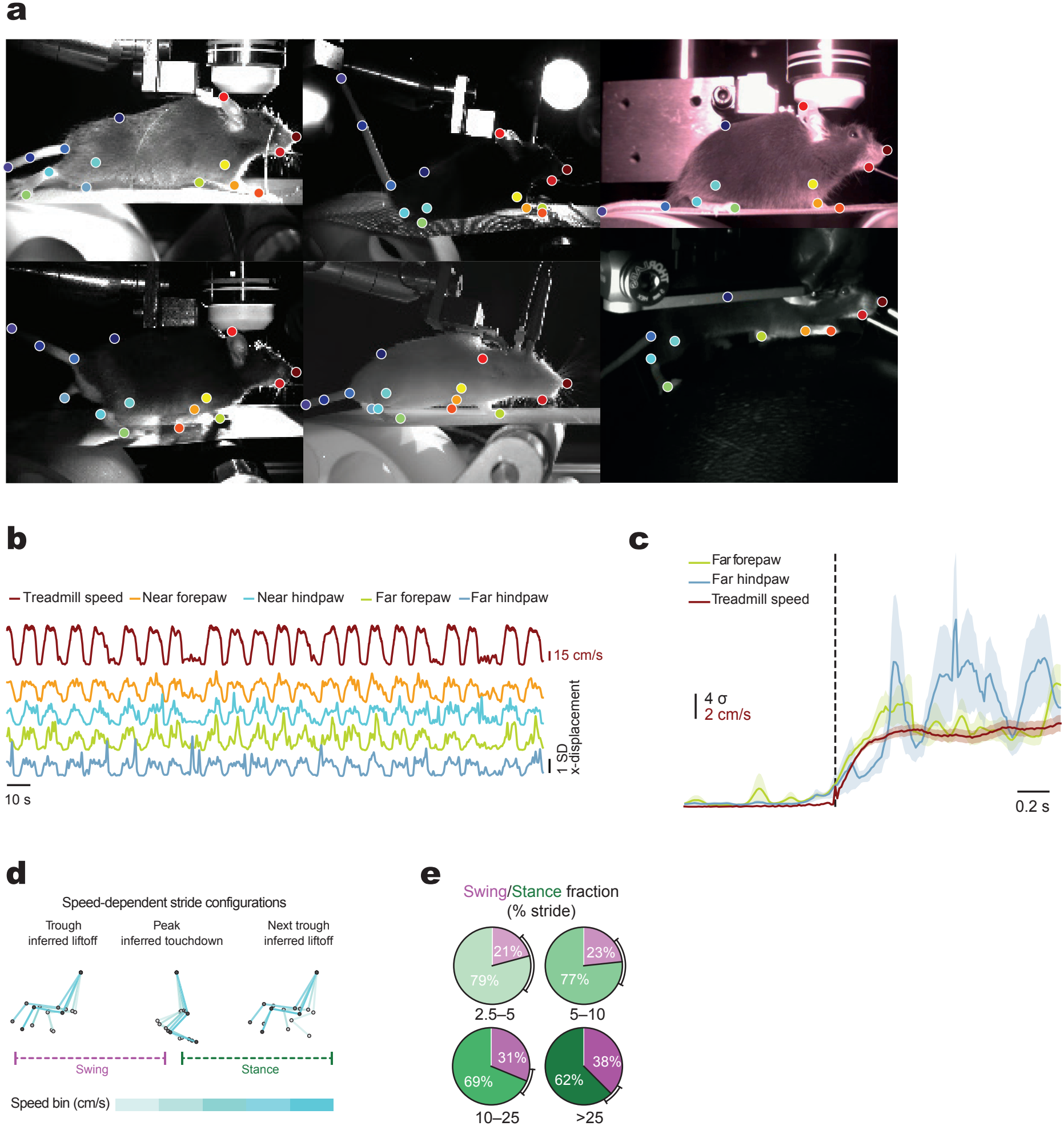
Body landmark tracking and speed-dependent hindpaw kinematics. **a**, Example body view frames with tracked landmarks across different recording conditions and postures. **b**, Example treadmill speed and horizontal displacement of near and far forepaws and hindpaws. Traces are vertically offset for display. **c**, Far forepaw and hindpaw motion aligned to treadmill movement onset (dashed line), with simultaneously measured treadmill speed. Lines and shading show mean *±* s.e.m. across movement onsets in the example recording. **d**, Median hindlimb configurations across completed strides within each speed bin of the example recording, shown at inferred liftoff, touchdown and subsequent liftoff. Configurations are aligned to the body axis and coloured by speed bin. Trough-to-peak and peak-to-trough intervals define inferred swing and stance, respectively. **e**, Median swing (magenta) and stance (green) fractions across accepted strides within each speed bin of the same recording. Percentages show median fractions; outer black arcs indicate the interquartile range of the swing-to-stance transition.

**Figure S10.**
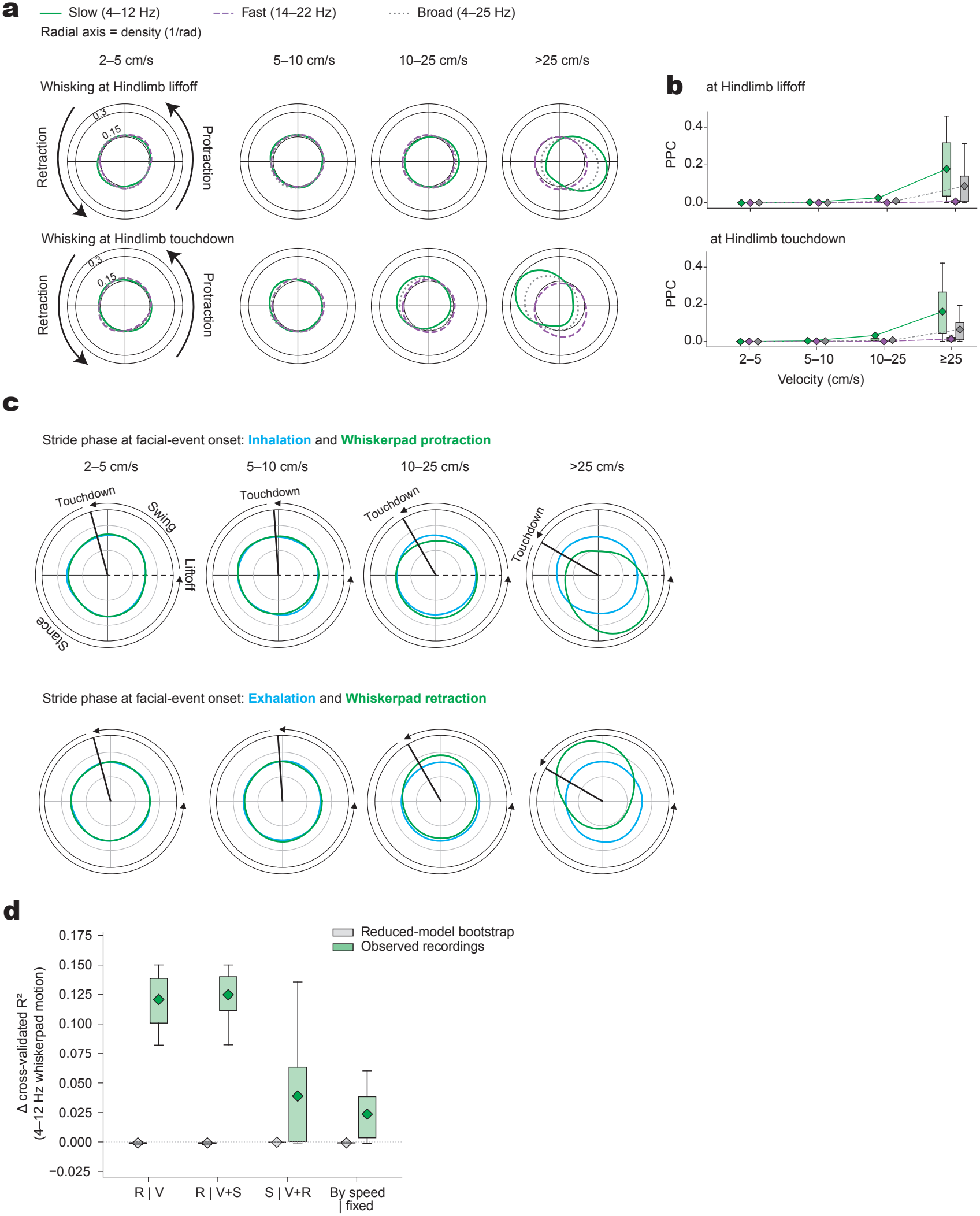
Frequency dependence of whiskerpad–stride coordination and controls for predictive model gains. **a**, Whiskerpad phase distributions at hindlimb liftoff and touchdown across four treadmill speed bins, calculated for slow (4 *−* 12 Hz), fast (14 *−* 22 Hz) and broad-band (4 *−* 25 Hz) motion. Curves show mean densities across seven recordings; radial axes indicate probability density. Dotted circles indicate uniform density. The same stride events were used for all three bands. **b**, Corresponding recording PPC. Diamonds show means across recordings; boxes show interquartile ranges, with whiskers extending to the most extreme observations within 1.5 times the interquartile range. Lines connect means across speed bins. **c**, Reciprocal distributions showing hindlimb stride phase at inhalation and whiskerpad protraction onset (top), and at exhalation and whiskerpad retraction onset (bottom). Curves show mean densities across recordings. Liftoff defines the start of the stride cycle; solid radial lines mark the median touchdown phase within each speed bin. Arrows indicate swing and stance. **d**, Gains in cross validated *R*^2^ for predicting 4 *−* 12 Hz whiskerpad motion, compared with reduced-model bootstrap controls. Contrasts quantify the addition of respiratory timing to velocity alone (R | V) or velocity and stride timing (R | V+S), stride timing to velocity and respiratory timing (S | V+R), and speed dependent timing coefficients to fixed coefficients. Green boxes summarize observed gains across seven recordings; grey boxes summarize group mean gains from 999 reduced-model bootstrap draws, generated by randomly reversing residual signs within 10-s temporal blocks. Models used five temporal folds with a 2 *s* exclusion buffer. Diamonds indicate means; boxes show interquartile ranges, with whiskers defined as in b.

**Figure S11.**
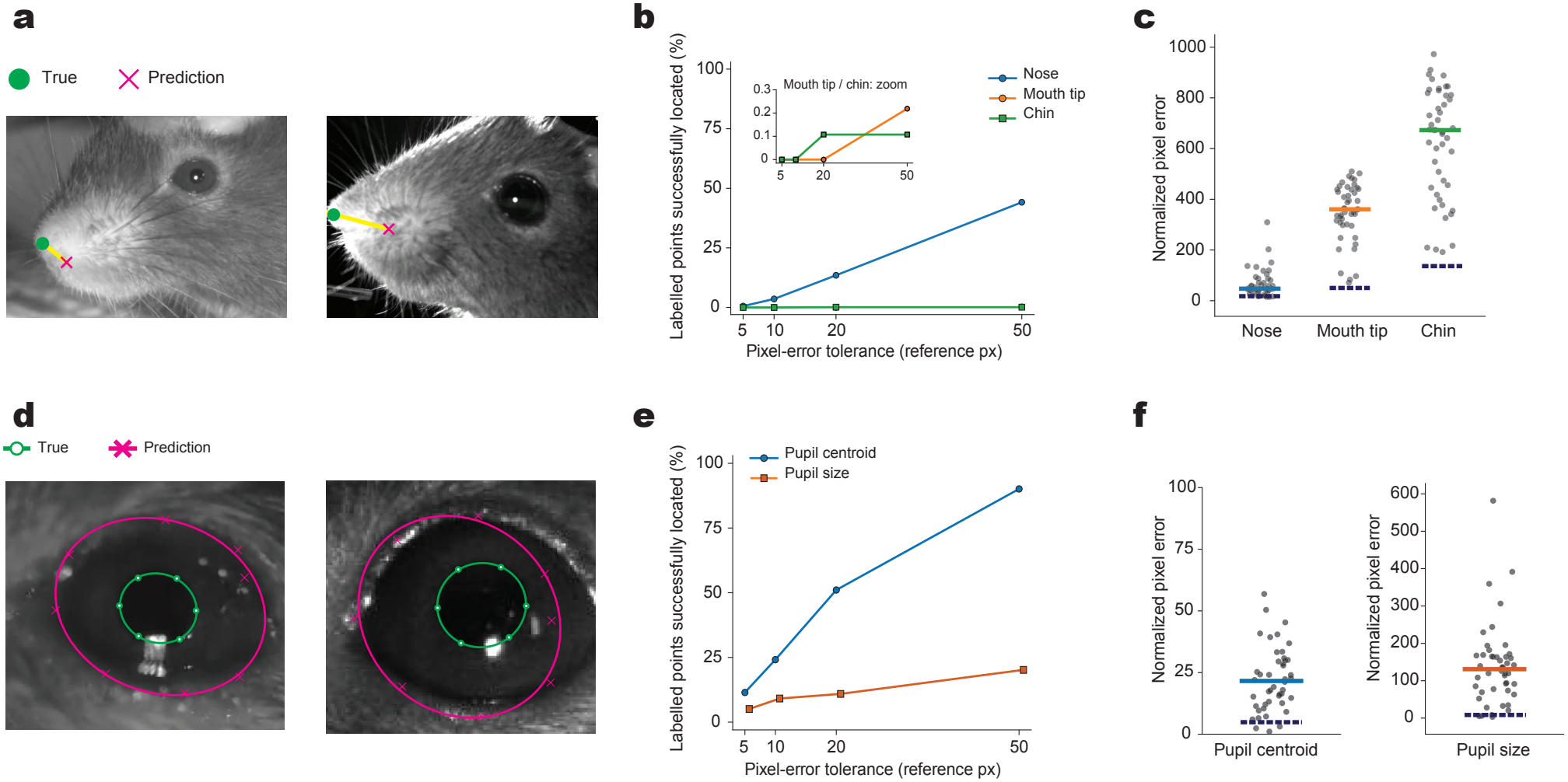
Evaluation of DeepLabCut Model Zoo predictions. Facial landmarks were predicted using `SuperAnimal-Quadruped` (`HRNet-W32` with a faster `R-CNN ResNet-50-FPN-v2` detector), and pupil landmarks using the `mouse_pupil_vclose` model (`ResNet-50`), without additional training or adaptation. **a**,**d**, Example facial-landmark predictions (**a**) and fitted pupil boundaries (**d**), shown in magenta alongside manual annotations in green. Lines in **a** connect corresponding landmark positions; pupil outlines show ellipses fitted to manual and predicted landmarks. **b**,**e**, Percentage of manually annotated points or eligible pupil images with errors within the indicated tolerances; missing predictions count as unsuccessful. Pupil centroid and diameter were evaluated separately. The inset in **b** enlarges the mouth-tip and chin results. **c**,**f**, Facial-landmark (**c**) and pupil (**f**) error distributions. Grey points represent recording-level median errors; coloured horizontal bars indicate medians across recordings. Purple dashed lines indicate RodeOFlow reference errors on the separate IBL dataset, calculated as medians across recording-level mean errors for facial landmarks (nose, 20.81; mouth tip, 40.18; chin, 140.67 reference pixels) and recording-level median errors for pupil measurements (centroid, 3.48; diameter, 4.50 reference pixels). Errors were normalized by image diagonal to a reference resolution of 1248 *×* 1024 pixels.

**Figure S12.**
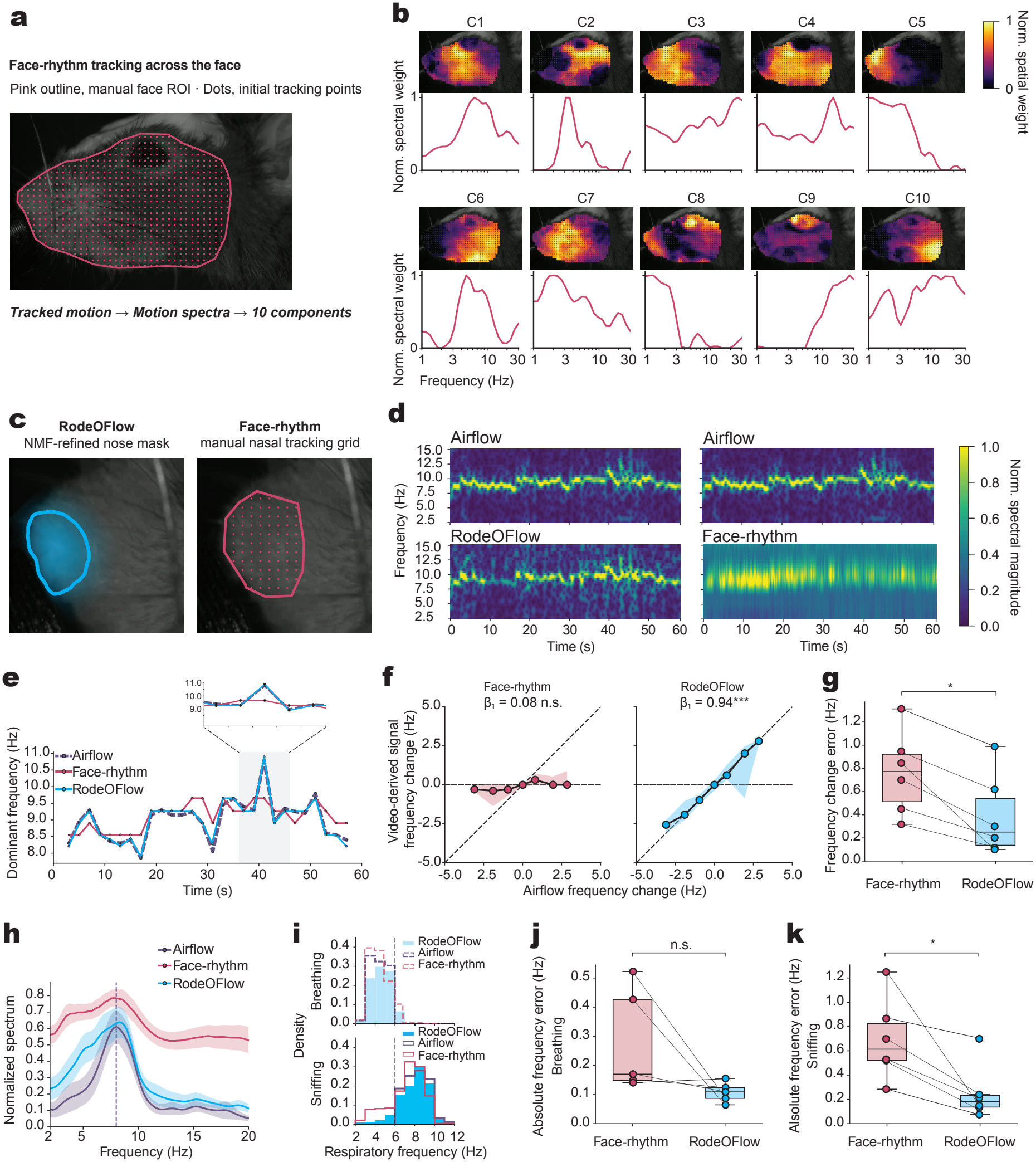
Comparison of RodeOFlow and Face-rhythm estimates of respiratory frequency against nasal airflow groundtruth. **a**, Example Face-rhythm tracking grid across the face. The pink outline marks the manually defined region of interest, and dots indicate initial tracking points. **b**, Normalized spatial weights (maps) and spectral weights (curves) for the ten components extracted from facial motion. **c**, Nasal regions used for comparison with airflow. RodeOFlow used a nose mask refined by non-negative matrix factorization (left), and Face-rhythm used a manually defined nasal tracking grid (right). **d**, Example spectrograms of simultaneously recorded airflow (top) and nasal motion (bottom) from RodeOFlow’s nose dense optical flow (DOF) projection and Face-rhythm. **e**, Dominant frequency over time for the recording in **d**. The inset enlarges the shaded interval. **f**, Video-derived changes in dominant frequency plotted against airflow-derived changes. The dashed diagonal indicates equality, and *β*_1_ denotes the regression slope. **g**, Error in the estimated frequency change for each method. **h**, Normalized spectra of airflow and the two nasal motion signals. The dashed line marks the dominant airflow frequency. **i**, Distributions of airflow- and video-derived respiratory frequencies during airflow-defined breathing (*<* 6 Hz, top) and sniffing (*≥* 6 Hz, bottom). **j**,**k**, Absolute error relative to airflow-derived frequency during breathing (**j**) and sniffing (**k**). In **g**,**j**,**k**, each point represents one recording (*n* = 6 in **g** and *n* = 5 each in **j** and **k**). Lines connect estimates from the same recording, and boxes show medians and interquartile ranges. \**P <* 0.05, \*\*\*\**P <* 0.0001. n.s., not significant.

**Figure S13.**
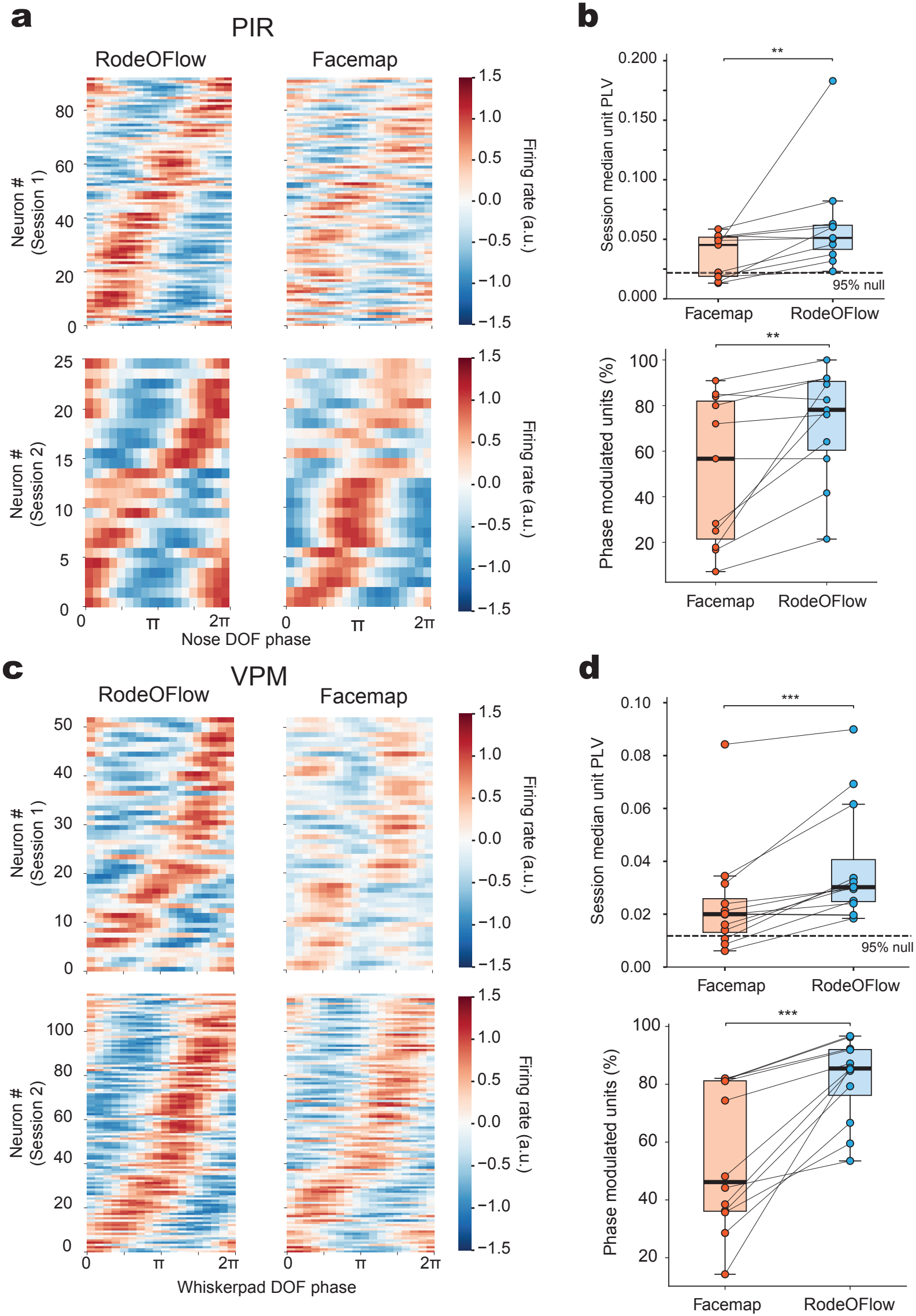
Comparison of RodeOFlow and Facemap estimates of neural phase locking to respiration and whisking. **a**, Respiratory cycle-dependent activity of piriform cortex (PIR) units in two example sessions, shown as z-scored firing rates across respiratory phase estimated from RodeOFlow or FaceMap nose motion (related to **Fig. 3l–n**). **b**, Median unit phase locking value within each PIR session (top) and percentage of units with significant respiratory phase modulation (bottom). **c**, Whisking cycle-dependent activity of ventral posteromedial thalamic nucleus (VPM) units in two example sessions, shown as z-scored firing rates across whisking phase estimated from RodeOFlow or FaceMap whiskerpad motion (related to **Fig. 4f–h**). **d**, Median unit PLV within each VPM session (top) and percentage of units with significant whisking phase modulation (bottom). **a**,**c**, Unit order was determined from even trials according to preferred phase and applied unchanged to the independently calculated odd trial activity shown in the heatmaps. **b**,**d**, Points represent sessions (*n* = 11 in **b** and *n* = 12 in **d**), and lines connect estimates from the same session. Box centres show medians, and box limits show interquartile ranges. Dashed horizontal lines mark the 95th percentile of the surrogate null distribution for session median phase locking value. Methods were compared using paired Wilcoxon signed-rank tests (\*\**P <* 0.01, \*\*\**P <* 0.001).

## Supplementary videos

**Supplementary Video 1. Simultaneous tracking of facial and body movements using RodeOFlow**

Example of synchronized facial and body recordings from a head-fixed mouse during locomotion. Top, left to right, regional dense optical flow (DOF), pupil tracking and body landmark tracking. Coloured outlines delineate facial regions of interest. Arrow orientation and colour indicate local movement direction, as indicated by the colour wheel, and arrow length reflects movement magnitude. White points indicate pupil landmarks, with the fitted pupil boundary shown in magenta and its centroid in yellow. Bottom, corresponding traces of nose and whiskerpad DOF, mouth and cheek movement magnitude, pupil diameter, horizontal forepaw and hindpaw positions, and vertical tailbase position. White vertical lines indicate inferred hindpaw liftoff and grey shading indicates swing duration. Coloured dots mark the current frame at time zero. Playback speed is 0.2*×* original speed.

**Supplementary Video 2. Tracking pupil dynamics, eyeblinks and saccades using RodeOFlow.** Examples of pupil dilation and constriction, eyelid closure and rapid eye movements in head-fixed mice. Pupil diameter is estimated from six tracked pupil landmarks (white), with the fitted boundary shown in magenta and the pupil centroid in yellow. Eyeblinks are illustrated by changes in the separation between the upper and lower eyelid landmarks (cyan). Saccades are illustrated by changes in horizontal pupil-centroid position relative to the tearduct. White arrows indicate the direction of centroid movement. Grey shading marks periods of eyelid closure or pupil-centroid movement. The dashed vertical line and coloured dots indicate the current video frame. Pupil dynamics are shown at 10*×* playback speed and eyeblinks and saccades at 0.1*×* playback speed

**Supplementary Video 3. Extraction of facial movement dynamics using dense optical flow**

Step-by-step illustration of facial movement extraction using RodeOFlow in a head-fixed mouse. The original recording is first shown, followed by DOF computed across the face. Arrows indicate local movement vectors, with colour encoding movement direction according to the colour wheel (top left) and arrow length reflecting movement magnitude. Tracked facial landmarks and their geometric relationships are then overlaid to illustrate the initial localization of facial regions of interest. Nosetip (cyan), whiskerpad center (megenta), cheek center (green) and mouthtip (orange) are subsequently used as spatial priors for NMF. Whiskerpad and nose dynamics are then isolated and illustrated by flow vectors within the corresponding NMF-derived regions. Within both regions, optical flow vectors are averaged and the resulting vector is projected onto its dominant axis of movement to obtain a signed movement trace. First, the nose region is highlighted, with its colour indicating the phase of the obtained nasal motion trace (blue). It is overlaid with simultaneously recorded respiratory airflow (red). Afterwards, the same procedure is illustrated for the whiskerpad, with the extracted movement trace (green) overlaid with the manually tracked trajectory (red; tracked position indicated by the red dot). The vertical white line marks the current video frame. Playback speed is 0.13*×* original speed.

**Table 1.** Hardware and software specifications for dense optical flow runtime benchmarks.

| **Configuration in Extended Data Fig. 3** | **Dense optical flow imple-mentation** | **CPU** | **GPU** | **System RAM** | **Operating system** | **OpenCV version and build** | **Cores or SMs** |
|---|---|---|---|---|---|---|---|
| GPU (Farnebäck) | OpenCV CUDA Farnebäck | — | A100 | 80 GB | Rocky Linux 8.10 | 4.11.0 (AVX2 enabled) | 1 GPU (108 SMs) |
| MacBook CPU (DIS) | OpenCV CPU DIS | Apple M5 | — | 32 GB | macOS 27.2.1 | 4.11.0 (AVX2 disabled) | 10 |
| CPU (DIS) | OpenCV CPU DIS | Intel Core i5-14500 | — | 16 GB | Windows 11 | 4.11.0 (AVX2 enabled) | 20 |

**Table 2.** Throughput of dense optical flow across devices and video resolutions. Values are mean (SD) throughput in frames per second across 100 runs per configuration and resolution. Each run processed 3,600 video frames. Throughput was calculated by dividing the number of processed frames by the measured runtime.

| **Resolution (pixels)** | **GPU (Farnebäck)** | **MacBook CPU (DIS)** | **CPU (DIS)** |
|---|---|---|---|
| 320 × 256 | 233.34 (2.21) | 111.79 (5.1) | 55.14 (4.03) |
| 640 × 512 | 129.27 (1.95) | 66.02 (0.7) | 32.83 (1.58) |
| 1280 × 1024 | 92.4 (2.61) | 30.39 (1.2) | 12.49 (0.12) |

